# RESISTANCE AND TOLERANCE TO RAS INHIBITION CONVERGE ON A SHARED TARGETABLE VULNERABILITY IN *NRAS*-MUTANT MELANOMA

**DOI:** 10.64898/2026.12.01.770541

**Authors:** Brittany Lipchick, Segundo Del Aguila, Yulissa A. Tirado, Romina Garavito-Salini Casas, Zhiyuan Zhang, Adam N. Guterres, Julie S. Barber-Rotenberg, Taliyah Evans, Connor J. Hennessey, Maria Karakousis, Shujing Liu, Martina De Bortolli, Austin Vogt, John L. Pezzullo, Riku Tanaka, Kanupriya Whig, David C. Schultz, Xiangfan Yin, Qin Liu, Avi Srivastava, Meenhard Herlyn, Xiaowei Xu, Sydney M. Shaffer, Jeffrey D. Winkler, Ronen Marmorstein, Jessie Villanueva

## Abstract

*NRAS*-mutant (*NRAS*^Mut)^ melanoma remains one of the most treatment-refractory cancers, lacking approved targeted therapies that deliver durable responses. Although RAS inhibitors (RASi) represent a therapeutic breakthrough, resistance limits efficacy. Furthermore, mechanisms underlying RASi tolerance in *NRAS*^Mut^ melanoma have not yet been investigated. We show that S6K2-PPAR is a critical survival dependency in this setting and targeting this subnetwork sensitizes *NRAS*^Mut^ melanoma to RASi. We demonstrate that a subset of *NRAS*^Mut^ melanoma cells exists in a primed state prior to drug exposure, enabling survival through RASi treatment and fueling the emergence of acquired resistance. Intrinsic resistance, and drug-tolerant persistence converge on a shared S6K2-PPAR subnetwork dependency, identifying this pathway as a unified and therapeutically exploitable vulnerability of RASi failure in *NRAS*^Mut^ melanoma. Combining two clinically approved agents that phenocopy S6K2 inhibition with the multi-RAS(ON) inhibitor daraxonrasib, depletes persister cells and prolongs tumor control. Our findings provide an immediately translatable strategy for targeting RASi resistance in *NRAS*^Mut^ melanoma and reframe drug tolerance not as an unavoidable consequence of treatment but as an actionable, pre-existing cellular state.

## INTRODUCTION

Melanoma treatment has advanced substantially over the past decade, yet *NRAS*-mutant tumors remain among the most difficult to treat. *NRAS* mutations occur in 20–25% of melanomas leading to persistent MAPK signaling and promoting cell proliferation, survival, and tumor progression^1–5^. Immune checkpoint inhibitors (ICIs) are first-line treatment for melanoma; however, nearly half of patients do not respond, and many who do, eventually relapse^6–9^. No targeted therapy is approved for patients with *NRAS*-mutant melanoma, and effective options are lacking for those who progress on ICIs.

Multi-RAS(ON) inhibitors have renewed momentum against a target long considered undruggable. Daraxonrasib (RMC-6236; Revolution Medicines) is a tri-complex inhibitor that binds cyclophilin A and engages active, GTP-bound RAS, blocking effector interactions and suppressing the proliferation and survival of RAS-driven tumors^10,11^. Although daraxonrasib has shown unprecedented clinical activity across *RAS*-mutant tumors^12–14^, responses are often transient, and the mechanisms of resistance identified to date are predominantly genetic^15,16^. In patients whose tumors progress on treatment, recurrent alterations drive resistance by disrupting the tri-complex or reactivating downstream signaling. Specifically, RAS Y64 mutations weaken drug binding whereas, RAS Y71 or hypoactive BRAF mutations favor native RAS-RAF signaling. Other genetic alterations affect *MAP2K1/2*, *KRAS* copy number, or PI3K/mTOR signaling^16–18^. In the few patients with *NRAS*-mutant melanoma studied to date, progression was associated with bypass alterations in *BRAF*, *PIK3CA*, *MTOR*, and *ERBB3*^16^. Distinct daraxonrasib resistance mechanisms have also been reported in melanoma models^19,20^. However the non-genetic mechanisms underlying intrinsic resistance and the survival of residual drug-tolerant persister cells remain largely unknown.

S6K1 and S6K2 are highly homologous paralogs of S6K, a serine/threonine kinase that is active across cancer types and associated with drug resistance in small-cell lung, breast, and prostate cancers^21–25^. S6K regulates transcription, protein translation, metabolism, and cell survival, and is a promising drug target^26,27^. However, pharmacological inhibition of S6K2 has been constrained by the high sequence and structural similarity between the two paralogs, which complicates the development of selective inhibitors. Although one S6K2 inhibitor has been reported^28^, the limited availability of well-characterized, selective pharmacological tools has hindered efforts to define the distinct biological and therapeutic roles of S6K2. Despite the overlapping functions of S6K1 and S6K2, we previously showed that genetic depletion of S6K2, but not S6K1, induces cell death in MAPKi-resistant *NRAS*-mutant melanoma^29^, identifying S6K2 as a selective survival dependency and a potential therapeutic vulnerability downstream of MAPK and PI3K signaling. Whether this dependency extends to resistance to direct RAS inhibition remains unclear.

Drug-tolerant persistence (DTP) presents a second challenge to durable responses. Drug-tolerant persister cells constitute a plastic subpopulation of tumor cells that survive treatment and can seed relapse, providing a reservoir from which acquired resistance may emerge^30,31^. In *NRAS*-mutant melanoma, the mechanisms underlying persistence during RAS inhibition have not yet been studied. Whether persisters arise through selection of a pre-existing cellular state, treatment-induced adaptation, or a combination of both remains unresolved in this context. Resolving these questions is essential for understanding therapeutic escape and designing combination strategies to prevent relapse.

Here, we investigate intrinsic resistance and drug-tolerant persistence during RAS inhibition in *NRAS*-mutant melanoma and identify a clinically actionable combination that addresses both.

## RESULTS

### CROSS-RESISTANCE TO RAS AND MEK/ERK INHIBITION IN *NRAS*-MUTANT MELANOMA UNCOVERS S6K2 AS A DRUGGABLE VULNERABILITY

Although the MAPK pathway is a central effector of oncogenic RAS signaling, MEK/ERK inhibitors (MAPKi) as monotherapy have failed to elicit meaningful responses in a substantial fraction of *NRAS*^Mut^ melanomas^32–33^. To determine whether direct RAS inhibition overcomes MAPKi resistance in *NRAS*^Mut^ melanoma, we profiled the pan-RAS(ON) inhibitor daraxonrasib (RASi) across a panel of melanoma cell lines that we previously characterized for their response to MEKi/ERKi (MAPKi)^29^. Sensitivity to RASi mirrored response to MAPKi across the entire panel: MAPKi-resistant lines were also resistant to RASi (<40% cell death), and MAPKi-sensitive lines responded (≥40% cell death) to RASi (Figure 1A). Importantly, although MAPKi-sensitive cells have higher basal pERK levels, RASi suppressed ERK phosphorylation in both sensitive and resistant models, indicating that the lack of response is not due to insufficient target engagement (Figure 1B). Additionally, RASi was coupled to inhibition of pS6 in MAPKi-sensitive, but not in MAPKi-resistant cells (Figure 1B). Furthermore, response to the RASi daraxonrasib was similar to the effects of the MEKi trametinib in 3D-collagen embedded spheroids (Figure 1C), suggesting that a common resistant state may limit the efficacy of current MAPKi targeted therapies, including daraxonrasib. Based on these results and our previous studies^29^, we postulated that S6K2 could be an actionable vulnerability to target RASi/MAPKi-resistant *NRAS*^Mut^ melanoma.

**Figure 1:**
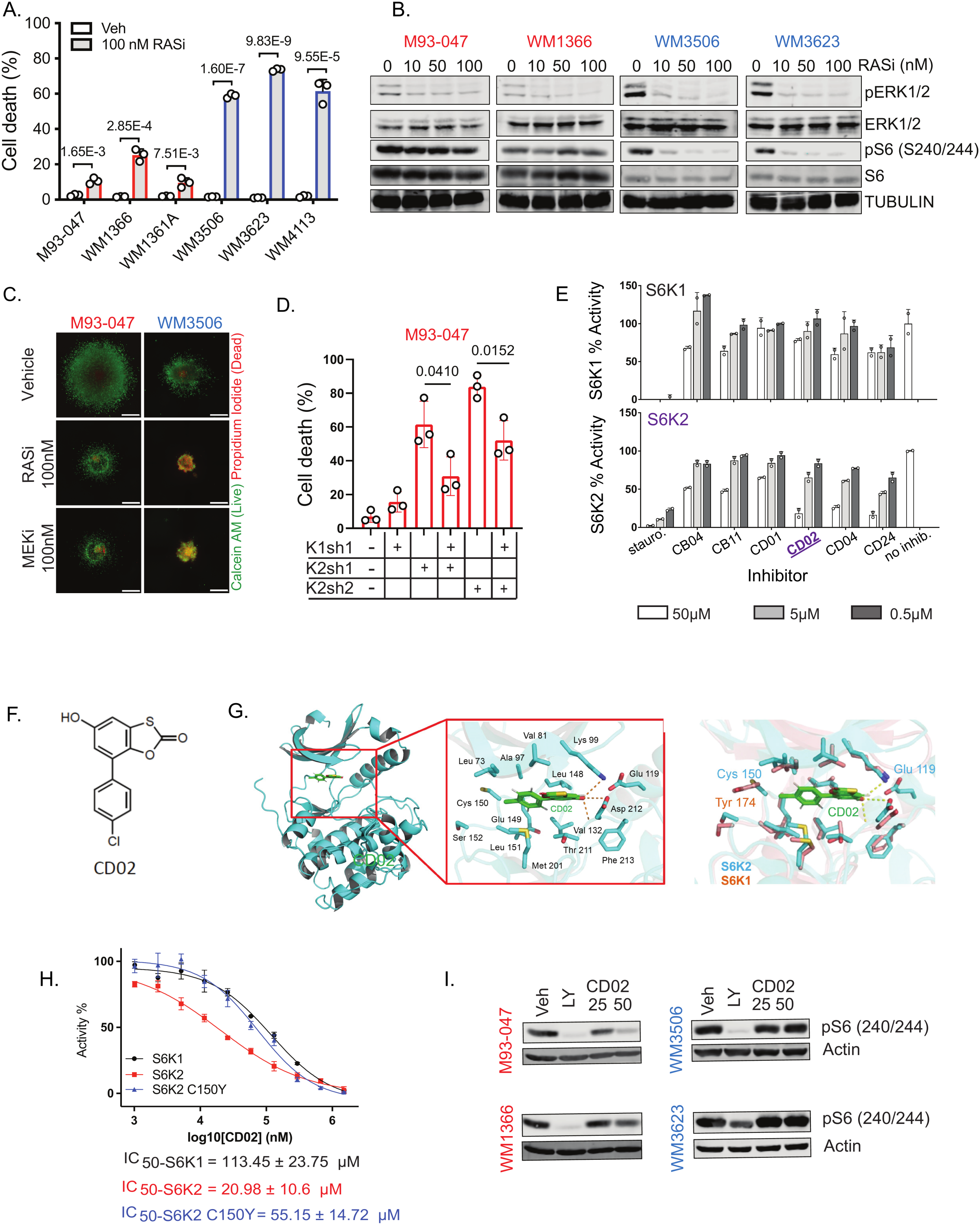
S6K2 is a vulnerability in RASi-resistant *NRAS*-mutant melanoma. (A) Cell death assessed by AnnexinV/PI positivity following treatment of *NRAS*^MUT^ melanoma cell lines treated with Vehicle (Veh) or the multi-RAS(ON)i daraxonrasib (RASi, 100nM) for 72 h. Data are mean ± SD; n=3; unpaired two-tailed Students *t-*test. (B) Immunoblotting of MAPKi-resistant (M93-047 and WM1366) and MAPKi-sensitive (WM3506 and WM3623) cells treated for 24 h with increasing concentrations of daraxonrasib (RASi). (C) Fluorescence microscope images of *NRAS*^MUT^ melanoma MAPKi-resistant (M93-047) and MAPKi-sensitive (WM3506) 3D collagen-embedded spheroids treated with vehicle, RASi (daraxonrasib, 100nM), or MEKi (trametinib, 100nM) for 5 d. Spheroids stained with Calcein (AM) (green; live cells) and propidium iodide (red; dead cells). Representative images of three independent replicates; scale bars, 500 µm. (D) M93-047 cells were transduced with EV (-) or the indicated S6K1/2 shRNA (K1/K2sh). Cell death (AnnexinV/PI) assessed 7d after transduction (mean ± SD; *n*=3; unpaired two-tailed Students *t* test) (E) Kinase activity of the most potent S6K2 inhibitors against purified S6K1 (top) or S6K2 (bottom). Staurosporine is shown as a nonselective kinase inhibitor control for comparison. Activity is expressed as percentage of the non-inhibitor control. (F) Chemical structure of CD02 (7-(4-chlorophenyl)-5-hydroxybenzo[*d*][1,3]oxathiol-2-one). (G) (Left) CD02 docked into an Alphafold model of the S6K2 kinase domain. The lowest energy docking model, created with OpenEye Scientific Software, shown in zoom-out and (Right) zoom-in views with surrounding S6K2 residues. Superposition of the S6K1 structure (PDB 4RLP with the FL772 inhibitor removed) with the S6K2/CD02 model highlighting the corresponding S6K1 and S6K2 residues proximal to docked CD02 (right). (H) Dose-dependent inhibition of purified S6K2, S6K2-C150Y, and S6K1 by CD02, measured using an in vitro radiometric kinase activity. IC50 values were determined by nonlinear regression. (I) Immunoblot of MAPKi-resistant (M93-047, WM1366; left) and MAPKi-sensitive (WM3506, WM3623; right) cells treated with vehicle (DMSO; Veh), pan-S6K inhibitor LY2584702 (LY; 10 µM), or S6K2i CD02 (25, 50 µM) for 24 h. See also Figure S1.

Whereas depletion of S6K2, but not S6K1, triggered cell death in RASi/MAPKi-resistant cells, concomitant S6K1 and S6K2 depletion diminished these effects (Figure 1D, Figure S1A). Accordingly, neither treatment with pan-S6K or mTORC1 inhibitors, which concomitantly inhibit both S6K1 and S6K2, nor S6K1i, triggered cell death in *NRAS*^Mut^ melanoma cells (Figure S1B), highlighting the need for selective S6K2 inhibition. Although selective S6K2 inhibitors are not yet commercially available, one compound developed as a chemical probe and reported to inhibit S6K2^28^ has established that paralog selectivity is achievable, yet additional chemotypes are needed for therapeutic development. We therefore screened a diverse ∼44,000 compound library filtered to include only “drug-like” compounds and excluded pan-assay interference compounds (PAINS)^34^ to identify inhibitors preferentially targeting S6K2 (Figure S1C). The six most potent compounds that exhibited dose-dependent S6K2 inhibition were subsequently evaluated against recombinant S6K1 (residues 1-421, T412E, co-expressed with PDK1 in insect cells)^35^ (Figure 1E). CD02 was selected for further characterization based on its preferential selectivity for S6K2 relative to S6K1 (Figure 1E-F).

Given that the crystal structure of S6K2 has not yet been resolved, we used an AlphaFold model of the S6K2 kinase domain^36^ as a receptor for docking CD02 into the ATP-binding site using both the OpenEye Scientific Software and AutoDock Vina^37^. We obtained consistent low energy poses in which the phenolic hydroxyl of CD02 is within hydrogen-bonding distance to the side chains of Lys99 and Asp212 and the backbone carbonyl of Val132 (Figure 1G). The model also suggested extensive van der Waals interactions with several non-polar residues within the S6K2 ATP-binding site and CD02 ring system (Figure 1G). Most interestingly, the chlorine atom on the CD02 phenyl group was predicted to be about 4Å away from the unique Cys150 of S6K2 (Figure 1G). Because this residue differs between paralogs, we asked whether it accounts for the selectivity of CD02. We replaced S6K2 Cys150 with the corresponding tyrosine in S6K1 and compared CD02 dose-dependent inhibition of S6K2, S6K2-C150Y, and S6K1 in biochemical kinase assays. CD02 led to a dose-dependent inhibition of S6K2 and S6K1 with IC_50_ values of ∼20 μM and 113 μM, respectively (Figure 1H). Mutating Cys150 to Tyr in S6K2 increased the IC_50_ from ∼20 to 55 μM, suggesting that this residue contributes to S6K2 selectivity. The potency of CD02 decreased with increasing ATP concentrations, consistent with the docking model and an ATP competitive mechanism of inhibition (Figure S1D). Additionally, in vitro competitive binding assays using recombinant S6K1 and S6K2 demonstrated that CD02 displaced the non-selective probe more effectively from S6K2 (IC_50_ ∼12.3 µM) than from S6K1 (IC_50_ ∼21.8 µM), suggesting that preferential binding to S6K2 may contribute to improved target-specific activity in cellular assays (Figure S1E).

To assess compound cellular permeability and target engagement, we conducted cellular thermal shift assays (CETSA) in M93-047 cells, which revealed greater thermal stability of S6K2 in the presence of CD02, indicative of direct binding of CD02 to S6K2 in cells (Figure S1F). CD02 inhibited phosphorylation of the ribosomal protein S6 (S6), a downstream target of S6K1 and S6K2, in the MAPKi-resistant cells, but not in the MAPKi-sensitive cells, suggesting that S6K2 primarily controls phosphorylation of S6 in MAPKi-resistant *NRAS*^Mut^ melanoma (Figure 1I). Because S6 can be phosphorylated by both paralogs, we silenced each kinase in MAPKi-resistant cells to determine the effect of CD02 on phospho-S6 levels. Silencing S6K2, but not S6K1, largely abolished the effect of CD02 on pS6 (Figure S1G). Altogether, these results indicate that CD02 could be used as a tool compound to target S6K2 in *NRAS*^Mut^ melanoma refractory to RASi.

### S6K2 inhibition sensitizes RAS-/MAPK-inhibitor-resistant melanoma to multi-RAS(ON) inhibitors

Having established a dependency on S6K2 in MAPKi-resistant melanoma (Figure 1D)^29^, we next asked whether pharmacological inhibition of S6K2 by CD02 recapitulates this effect. We first profiled signaling effects of CD02 in MAPKi-resistant cells by reverse phase protein array (RPPA), to define the pathways through which the compound acts. Treatment with CD02 activated the DNA damage pathway, perturbed metabolic processes, induced oxidative stress and triggered cell death, similar to the effects elicited by genetic depletion of S6K2^29^ (Figure 2A, Figure S2A). Treatment of *NRAS*^Mut^ melanoma cells with CD02 led to substantially more cell death in MAPKi-resistant cells than in MAPKi-sensitive cells (Figure 2B-C and Figure S2B). Importantly, CD02 did not trigger cell death in non-transformed primary human fibroblasts (Figure 2D). Similar to S6K2 depletion^29^, treatment with CD02, triggered a greater dose-dependent induction of ROS (Figure 2E-F, Figure S2C) and lipid peroxidation (Figure 2G-H, Figure S2D) in MAPKi-resistant compared to MAPKi-sensitive *NRAS*^Mut^ melanoma cells. Treatment with the ROS scavenger, N-acetyl cysteine (NAC) attenuated cell death, indicating that enhanced ROS triggered by CD02 contributed to cell death (Figure S2E), as did the pan-caspase inhibitor Z-VAD-FMK, indicating caspase-dependent apoptosis (Figure S2F). Altogether, these results reveal that CD02 phenocopies S6K2 depletion by inducing ROS accumulation and lipid peroxidation, triggering oxidative cell death, preferentially in MAPKi-resistant *NRAS*^Mut^ melanoma.

**Figure 2:**
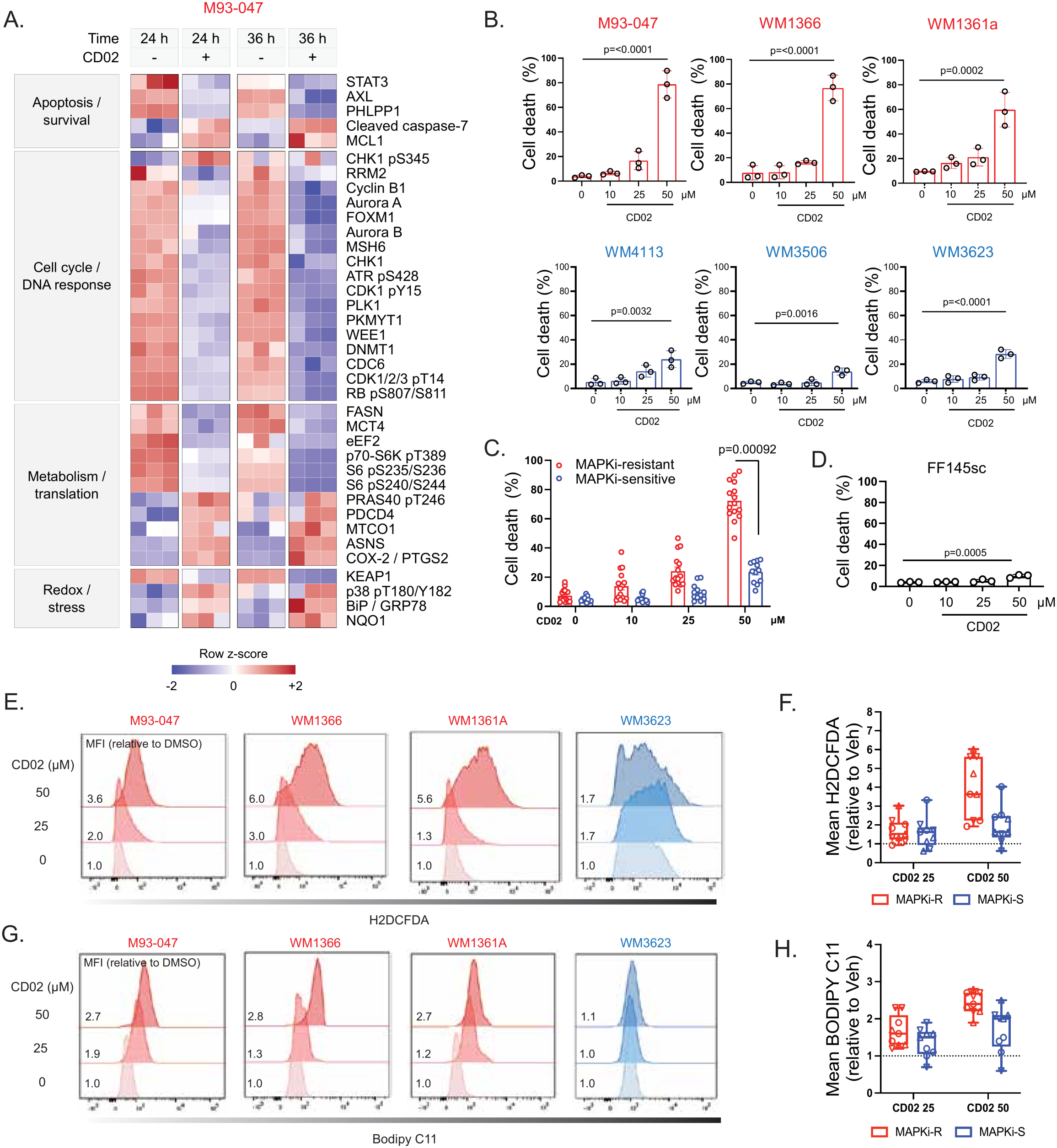
CD02 triggers cell death in MAPKi-resistant *NRAS*^Mut^ melanoma. (A) RPPA heatmap of M93-047 cells treated with DMSO (-) or 50 µM CD02 (+) for 24 or 36 h. Differentially abundant proteins and phosphoproteins are grouped by biological processes and clustered within modules. Color scale indicates row z-scores of normalized log2 RPPA signal; n=3 per condition and timepoint. (B) Cell death in *NRAS*^Mut^ melanoma cells treated with CD02 or DMSO (0) for 72h. MAPKi-resistant (Top, red: M93-047, WM1366, WM1361a) and MAPKi-sensitive (Bottom, blue: WM4113, WM3506, WM3623); mean +/-SD; n=3; *p* values calculated using one-way ANOVA followed by Dunnett’s multiple comparisons test. (C) Graph depicts pooled data for MAPKi-resistant cells (M93-047, WM1366, WM1361a, WM852, WM4265-1), and MAPKi-sensitive cells (WM4113, WM3506, WM3623, WM3268). For each line, cell death was averaged across three replicates. The cell-line averages were then grouped by MAPKi-resistant (n = 5) or MAPKi-sensitive (n = 4) status and compared using an unpaired, two-tailed Student’s *t*-test. (D) Cell death in primary human primary fibroblasts treated as in (B). (**E-G**) ROS [H2DCFDA; E-F] or lipid peroxidation [BODIPY C11; G-H] assessed by flow cytometry 48 h post-treatment. Representative histograms of three independent experiments (*n*=3) showing mean fluorescence intensity (MFI) relative to DMSO control. Box and whisker plots of pooled data for MAPKi-resistant [(M93-047 (circle), WM1366 (triangle), WM1361a (upside down triangle)] (*n*=3) and MAPKi-sensitive [(WM3623 (circle), WM3506 (triangle), WM4113 (upside down triangle)] (*n*=3) cell lines treated with CD02 (µM). Median, upper quartile, and lower quartiles are shown. Data are from three independent biological replicates. See also Figure S2.

Treatment with CD02 led to a dose-dependent decrease in viability of MAPKi-resistant spheroids but had minor effects in MAPKi-sensitive melanoma spheroids (Figure 3A). Consistent with reduced viability, CD02 treatment decreased spheroid size and increased cell death in MAPKi-resistant spheroids compared with vehicle-treated controls. In contrast, CD02 induced minor effects in MAPKi-sensitive spheroids (Figure 3B). Given the efficacy of CD02 killing 3D spheroids, we wondered whether the compound could induce anti-melanoma effects in vivo. We evaluated the anti-tumor effects of CD02 in NSG mice bearing MAPKi-resistant M93-047-derived xenografts (Figure 3C) using a pre-determined maximum tolerated dose (35 mg/kg). CD02 decreased the growth rate of MAPKi-resistant M93-047 tumors (Figure 3C), with modest weight loss and no other signs of toxicity (Figure S3H). Although tumors grew more slowly than vehicle controls, they continued to progress, raising the possibility that S6K2i monotherapy is insufficient, and that combinations may be required to curb these tumors. We therefore hypothesized that given that S6K2 is downstream of the PI3K/mTOR pathway in MAPKi-resistant *NRAS*^Mut^ melanoma^26,29^, inhibition of S6K2 might sensitize these tumors to RASi. To test this hypothesis, we combined our S6K2i CD02 with daraxonrasib. While neither daraxonrasib nor low-dose CD02 induced substantial cell death as single agents, the combination killed 80% of the cells, double the 40% predicted by independent action (Figure 3D). Combining both agents increased ROS and lipid peroxidation to similar levels as high-dose CD02 (Figure S3A-D).

**Figure 3:**
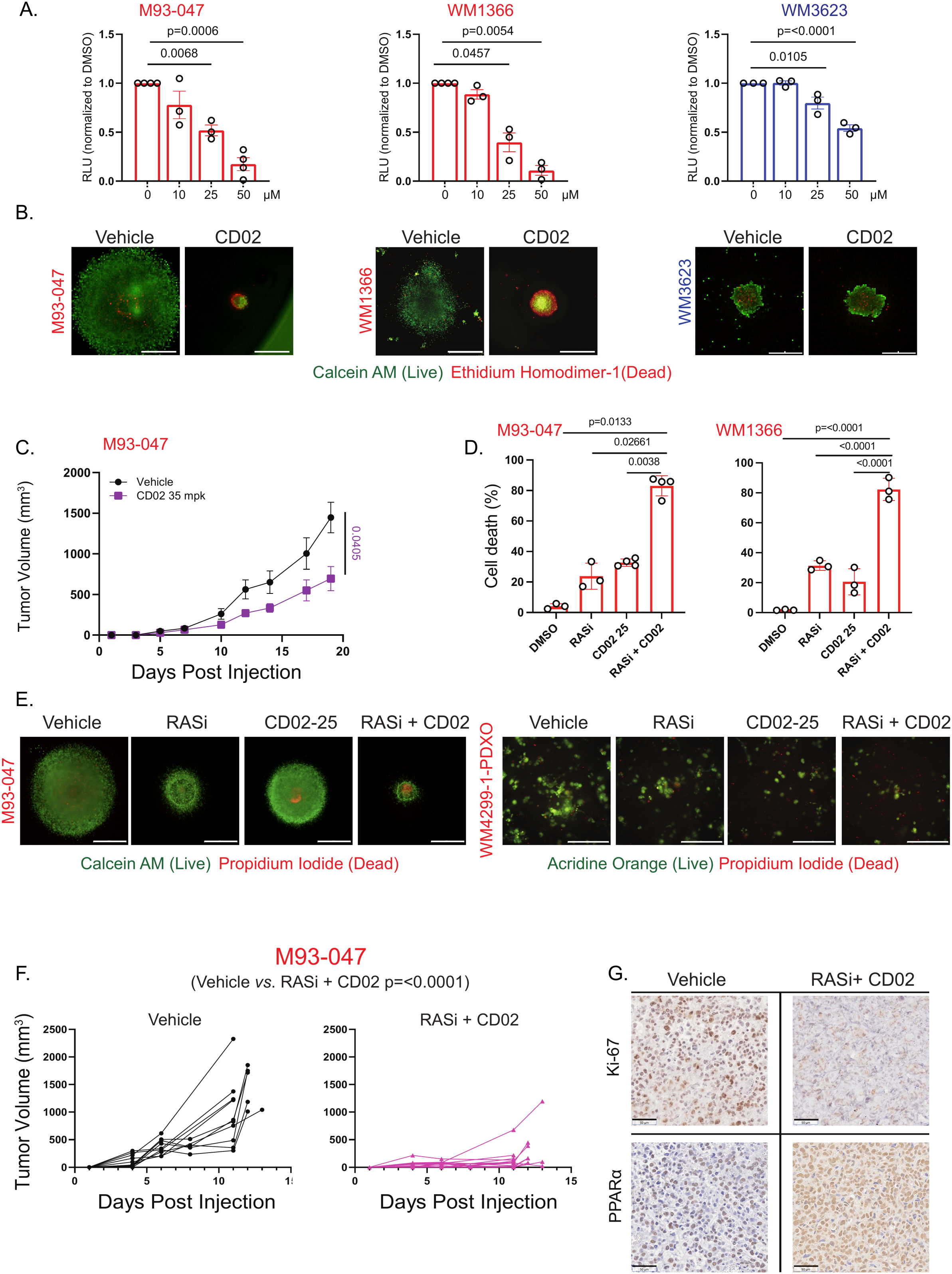
CD02 elicits anti-melanoma activity in 3D-models and in-vivo. (**A** and **B**) *NRAS*^Mut^ melanoma MAPKi-resistant (M93-047, WM1366) and MAPKi-sensitive (WM3623) 3D collagen-embedded spheroids treated with vehicle (0), or CD02 for 5 d. (A) Spheroid viability, assessed with CellTiter-Glo-3D, is represented by RLU (Relative Light Units). Graphs show mean ± SD (n=3); *p* values assessed by one-way ANOVA followed by Dunnett’s’s multiple comparisons test. (B) Representative images of spheroids stained with calcein (AM) (green; live cells) and ethidium bromide (red; dead cells); n=3 biological replicates; scale bars=1000 µm. (C) Mice bearing MAPKi-resistant M93-047-derived subcutaneous tumors were treated with vehicle (n=5), or S6K2i CD02 (35mg/kg; n=5) three days post tumor cell implantation. *P* value shown (vehicle *vs.* CD02 at day 19) was calculated using unpaired, two-tailed Students *t*-test. (D) Cell death (annexinV/PI) in MAPKi-resistant cells treated with RASi daraxonrasib (100 nM), or CD02 (25 µM), as single agents or in combination for 72 h. Data are mean ± SD; n=3, independent experiments; one-way ANOVA followed by Tukey’s multiple comparisons test (E) (Left) Representative images of M93-047 3D collagen-embedded spheroids stained with calcein (AM) (green; live cells), propidium iodide (red; dead cells) and (Right) WM4299-1 PDXO treated with vehicle, CD02 (25 µM), or RASi (100 nM) as single agents, or in combination for 5 d, and stained with acridine orange (green; live cells), propidium iodide (red; dead cells); scale bars, 1000 µm. (F) Growth curves of MAPKi-resistant M93-047-derived subcutaneous tumors (50mm^3^) treated with vehicle (N=10), or S6K2i CD02 (35mg/kg) + RASi (25mg/kg) (N=15). Tumor volumes were analyzed across all treatment groups using a mixed-effects model; p value denotes the treatment group-by-day interaction. Single-agent groups are shown in Figure S3E-F. (G) Immunohistochemistry of tumors from (F) resected 12 d post-treatment and stained for Ki-67 or PPARα. Scale bars; 50 µm. See also Figure S3.

Combining daraxonrasib with a low-dose of CD02 impaired the growth of MAPKi-resistant spheroids (Figure 3E, left) and PDX-derived organoids (PDXOs; Figure 3E, right) as well as induced cell death in both 3D models compared with vehicle-treated controls or single agents. Furthermore, the combination inhibited the growth of MAPKi-resistant xenografts (Figure 3F, Figure S3E-F) and significantly increased the survival of tumor bearing mice with no overt toxicity (Figure S3H). Additionally, whereas daraxonrasib and CD02 inhibited pERK and pS6, respectively (Figure S3G), the combination efficiently reduced proliferation and induced PPARα, a marker of S6K2 inhibition (Figure 3G)^29^.

To define the mechanism whereby CD02 sensitizes MAPKi-resistant melanoma to daraxonrasib, we profiled transcriptional and proteomic changes across conditions (Fig 4A-C). The combination closely resembled the transcriptional effects triggered by lethal-dose CD02 (Figure 4A, Figure S4A), indicating convergence on a shared molecular state. Combined RASi and CD02 treatment drove a transcriptional response characterized by suppression of MYC-driven translational programs and ribosome biogenesis, E2F-mediated cell cycle progression, and YAP-dependent EMT and invasive gene signatures. Concurrently, both treatments induced NRF2-dependent antioxidant programs and PPARα-driven lipid remodeling. Canonical NRF2 targets were coordinately upregulated, including the detoxification enzymes HMOX1, NQO1, and AKR1C1, the cystine transporter SLC7A11, the rate-limiting glutathione synthetic enzyme GCLC, and G6PD, which regenerates NADPH for glutathione recycling. Gene set analysis showed enrichment of ROS, and glutathione signatures. Despite coordinated induction of this antioxidant program, cells died by 72 h (Figure 4D), suggesting a state of profound metabolic and oxidative stress incompatible with cell survival.

**Figure 4:**
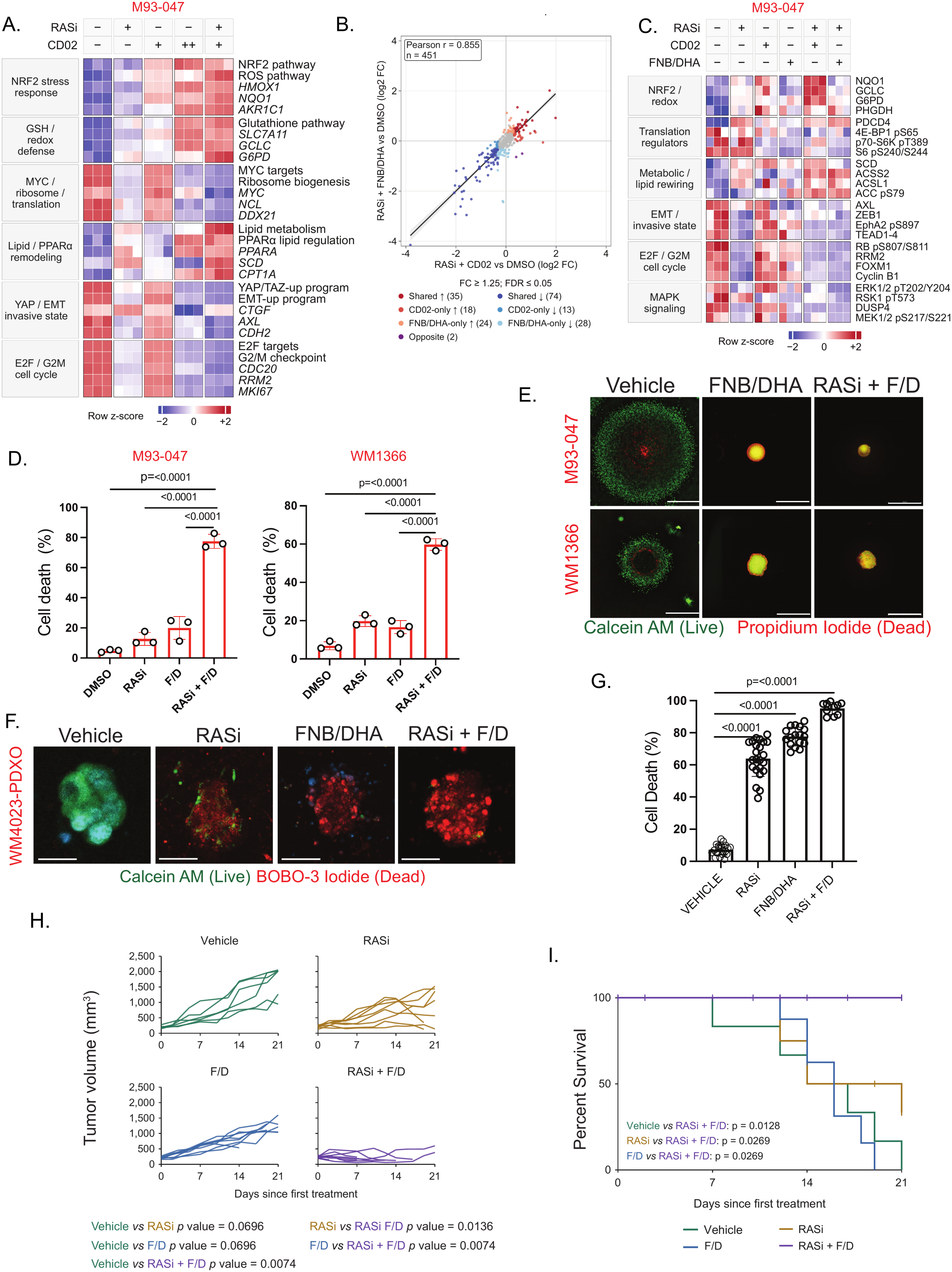
PPARα agonism phenocopies S6K2 inhibition and sensitizes MAPKi-resistant melanoma to daraxonrasib. (A) RNA-seq heatmap of MAPKi-resistant M93-047 cells treated with DMSO (-), RASi (100 nM), CD02 (25 (+) or 50 (++) µM), or the combination of RASi (100 nM) and CD02 (25 µM) for 24 h. Single-sample gene-set enrichment analysis (ssGSEA) scores and variance-stabilized gene expression values are grouped by biological process. Displayed genes and gene-set signatures show significant changes with RASi + CD02 *vs.* DMSO in at least one cell line (M93-047 or WM1366; FDR ≤ 0.05). Color scale indicates row z-scores; n = 3 per condition. (B) Correlation of RPPA log2 fold change relative to DMSO in M93-047 cells treated for 24 h with RASi (100 nM) + FNB/DHA (50 µM /3.75 µM) *vs.* RASi (100 nM) + CD02 (25 µM). Each point represents one antibody readout (451 readouts, Pearson’s *r* = 0.855). Line and shading indicate a linear fit and 95% confidence interval. Colors indicate response categories defined using FC ≥1.25 or ≤0.80 and FDR ≤0.05; category counts are shown in parentheses. (C) RPPA heatmap of M93-047 cells treated for 24 h with DMSO, RASi (100 nM), CD02 (25 µM), FNB/DHA (50 µM /3.75 µM), RASi (100 nM) + CD02 (25 µM) or RASi (100 nM) + FNB/DHA (50 µM /3.75 µM). Differentially abundant proteins and phosphoproteins are grouped by biological process. Color scale indicates row z-scores of normalized log2 RPPA signals; n = 3 per condition. (D) Cell death in MAPKi-resistant cells treated with RASi (100 nM), FNB/DHA (50 µM/5.6 µM) DHA, or triple combination for 72 h. Data are mean ± SD; n=3; one-way ANOVA followed by Tukey’s multiple comparisons test. (E) Representative images of *NRAS*^Mut^ melanoma MAPKi-resistant (M93-047, WM1366) 3D collagen-embedded spheroids treated with vehicle, FNB/DHA (50 µM/7.5 µM), or in combination with RASi (100 nM) for 5 d. N=3 independent experiments, scale bars, 1000 µm. (F) Representative images of WM4023 PDXOs treated with RASi (100nM), FNB/DHA (50 µM / 7.5 µM), or triple combination (7 days). Calcein AM (green; live cells), BOBO-3 Iodide (red; dead cells), n=3; scale bar, 100 µm. (G) Quantification of PDXO cell death (%). *p* values were calculated using one-way ANOVA followed by Dunnett’s multiple comparisons test. (H) Tumor growth curves for WM4023 PDX treated once tumors reached ∼200 mm^3^ with Vehicle (n=6), RASi (25 mg/kg) (n=8), FNB (200mg/kg)/DHA (300mg/kg) (n=9), or RASi (25mg/kg) + FNB (200mg/kg)/DHA (300mg/kg) (n=12). *p* values were calculated using Holm-Bonferonni correction for multiple comparisons. (I) Mice from (H) were followed until tumors reached a pre-determined volume (1000mm^3^). *p* values were calculated using log-rank (Mantel-Cox) test and Holm-Bonferonni correction. See also Figure S4.

We previously showed that genetic depletion of S6K2 induces PPARα and lipid metabolic remodeling, and that clinically available agents phenocopy this state^29^. Pharmacologic inhibition of S6K2 with CD02 produced similar effects, and the signaling profiles induced by CD02 and FNB/DHA were strongly correlated (Pearson r = 0.82; Figure S4B), as were the profiles induced by CD02 or FNB/DHA in combination with daraxonrasib (Pearson r = 0.855; Figure 4B). Because both combinations converge on the transcriptional output of S6K2 inhibition (Figure 4A), and induced similar biochemical effects (Figure 4C, Figure S4C), we pursued the clinical agents which offer a more direct path to translation.

Combining FNB/DHA with daraxonrasib resulted in similar accumulation of ROS, and lipid peroxidation as the doublet (FNB/DHA), yet stronger induction of cell death (Figure 4D and Figure S4D-E). The triplet also reduced viability of 3D spheroids and PDXOs relative to either FNB/DHA or daraxonrasib (Figure 4E-F). Moreover, treatment of MAPKi-resistant PDX-bearing mice with the triple combination led to tumor growth inhibition and increased survival (Figure 4H-I and Figure SF-G). Collectively, these findings identify PPARα-mediated lipid and redox homeostasis as a therapeutic vulnerability to combat tumors intrinsically resistant to RASi.

### RASi TREATMENT SELECTS FOR A PRE-EXISTENT, REVERSIBLE DRUG-TOLERANT PERSISTER STATE

Although new RAS inhibitors are promising targeted therapies for *NRAS*^Mut^ melanoma, durable responses can be limited by the emergence of drug-tolerant persister (DTP) cells in initially sensitive tumors. Therefore, we investigated whether intrinsic and adaptive resistance states share common biological features and sought to identify vulnerabilities associated with the DTP state. To this end, we first assessed the effect of prolonged RAS inhibition in MAPKi-sensitive *NRAS*^Mut^ melanoma cells. Treatment with 100 nM daraxonrasib readily decreased the viability of MAPKi-sensitive *NRAS*^Mut^ melanoma cells (Figure 5A). However, <10% of cells remain viable even after 10-21 days of continuous treatment with RASi (Figure 5A). We then asked whether these RASi-tolerant persisters (RTPs) adopted a stable drug-resistant state or a reversible phenotype, as is common in DTPs. *NRAS*^Mut^ parental melanoma cells were treated with RASi for 14 days to generate RTPs. Despite the potent cytotoxic activity of the RASi in parental cells, RTPs were refractory, with only a modest increase in cell death relative to vehicle (Figure 5B). Following a 1-4-week drug holiday, RTPs reverted to a drug-sensitive state, with subsequent RASi treatment inducing 50-70% cell death (Figure 5B). This indicates that the RTP survival is driven by a non-genetic mechanism^30^ and that the RTP state is phenotypically reversible, with melanoma cells adopting this state under drug treatment and exiting it upon removal of the selective pressure.

**Figure 5:**
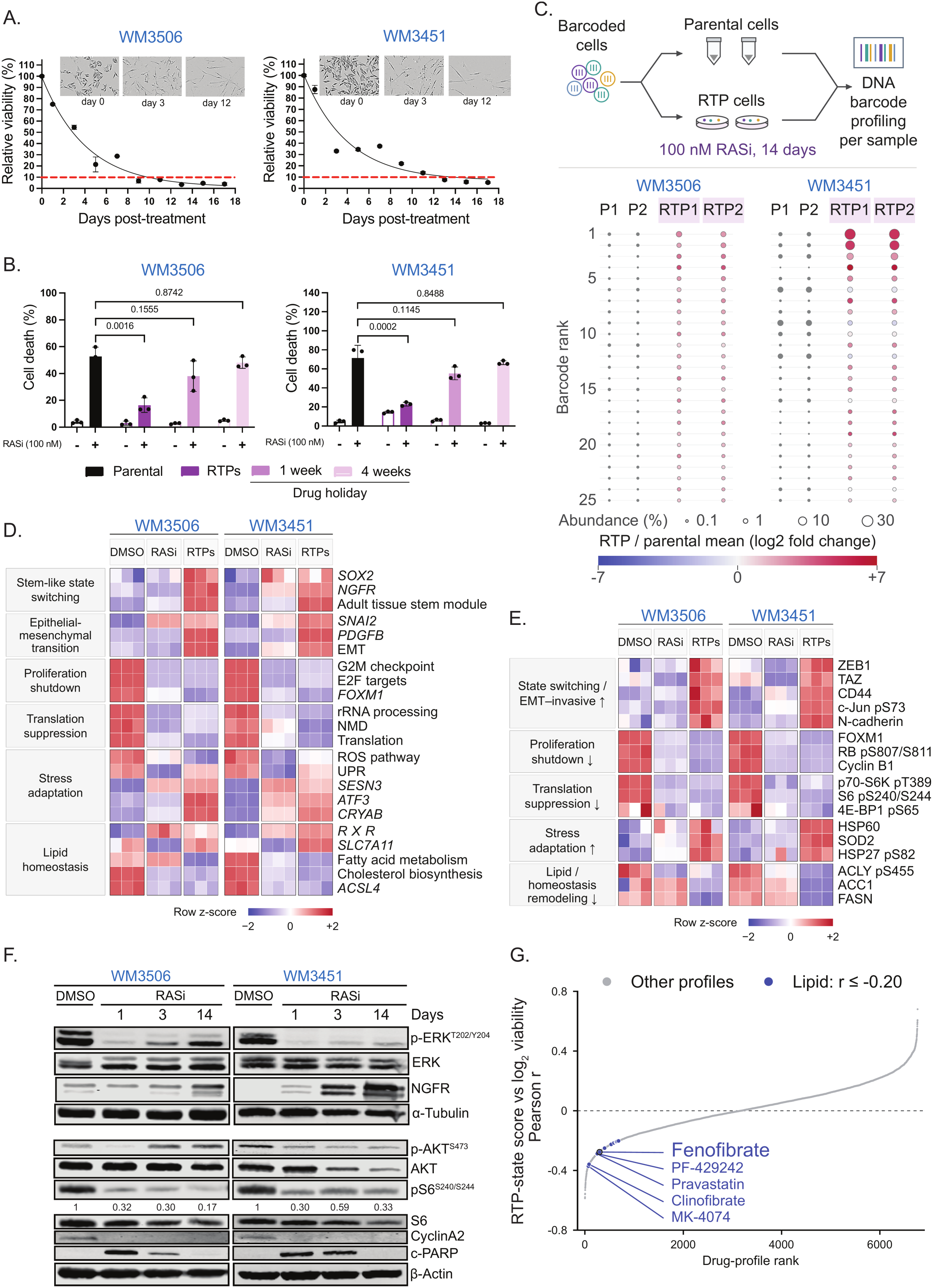
RASi-tolerant persisters arise from a pre-existing, reversible state and display targetable vulnerabilities. (A) Cell viability assessed by resazurin in MAPKi-sensitive cells (WM3506, WM3451) treated with 100nM RASi daraxonrasib for the indicated times (mean ± SD; *n*=3). Representative phase-contrast images of treated cells shown. (B) Cell death of parental and RTP (AnnexinV/PI) cells treated with RASi (100 nM). RTPs were cultured in the absence of RASi for 1 or 4 weeks (drug holiday) and then retreated with RASi (100 nM). Data are mean ± SD (n=3). RASi-treated groups were compared within each cell line using one-way ANOVA followed by Tukey’s multiple-comparisons test. (C) Top: Schematic of barcoded parental MAPKi-sensitive (WM3506, WM3451) cells before and after RASi treatment (RTP survivors, day 14). Bottom: Dot plot of barcode enrichment in RTPs relative to parental (P1, P2) cells (log2 fold change) for the top 25 barcodes by mean abundance in two independent replicates. (D) RNA-seq heatmap of WM3506 and WM3451 cells treated with DMSO, or RASi (100 nM) for 1 or 14 days (RTPs). Genes and gene-set signatures showing significant differences between RTPs and vehicle-treated controls in at least one cell line (FDR ≤ 0.05) are grouped by biological processes. Color scale indicates row z-scores of variance-stabilized normalized counts or ssGSEA scores, calculated within each cell line; n=3 biological replicates per condition and cell line. (E) RPPA heatmap of WM3506 and WM3451 cells under the same conditions described in (D), showing protein and phosphoprotein measurements grouped by biological processes. Color scale indicates row z-scores of normalized log2 RPPA signals; n=3 biological replicates per condition and cell line. (F) Immunoblotting of MAPKi-sensitive cells treated with DMSO (vehicle) or RASi (100 nM) for 1, 3, or 14 d. Numbers depicted under the pS6 blot indicate densitometric quantification of pS6 normalized to ß-Actin and expressed as fold change relative to vehicle control (DMSO). (G) PRISM Repurposing Public 24Q2 single-agent drug-response profiles ranked by Pearson correlation between the 100-gene RTP-state score and log₂ relative viability in melanoma models (6,767 profiles; n=35-45 models per profile). Negative correlations indicate lower relative viability with higher RTP-state scores. Lipid-metabolism-targeting profiles with r≤−0.20 are highlighted in blue (n=12); all other profiles are gray. The five strongest negative lipid correlations are depicted. See also Figure S5.

To determine if the competency to enter the RTP state is pre-determined or stochastically induced by drug treatment, MAPKi-sensitive WM3451 and WM3506 parental cells were labelled with a lentiviral barcode library prior to 14-day treatment with RASi (Figure 5C)^38^. Analysis of barcode abundance revealed that RTPs retained 35–38% and 13–17% of parental clonal diversity in WM3506 and WM3451, respectively (Figure S5A-B), with significant inter-replicate correlations (Pearson r = 0.669 and r = 0.707; Figure S5C), indicating that RTP competency is partially pre-determined but not genetically fixed. These results, together with the reversibility of the RTP state upon drug removal, support a model of partial epigenetic priming in which a subpopulation of cells exists in a state permissive to RTP entry prior to drug exposure.

To characterize the molecular programs underlying RTP establishment and identify pathways driving the epigenetic transition from parental to RTP state, we performed RNA-sequencing on parental cells, cells treated with daraxonrasib for 24 h, and on RTP populations in both cell lines (Figure 5D). Transcriptional profiling revealed that RTPs are slow- or non-cycling cells, similar to DTP populations described in BRAF-mutant melanoma and other tumor types^29,39–41^. Downregulation of proliferative gene signatures was confirmed at the cellular level by EdU incorporation (Figure S5D). While short-term RASi treatment induced G1 arrest in WM3506 and G2/M arrest in WM3451, both lines converged on G1 quiescence in the established RTP state, suggesting that the route to quiescence is cell-line dependent, but the endpoint is conserved. Additionally, RTPs exhibited a broad transcriptional reprogramming characterized by stem-like and epithelial-to-mesenchymal (EMT)-like transition gene signatures, suppression of the translational machinery, and differential expression of genes involved in stress adaptation and lipid homeostasis. Interestingly, the RTP transcriptional landscape had notable similarities to cell lines intrinsically resistant to RASi (Figure 4A and Figure S4A, Figure 5D), collectively defining a deeply remodeled cellular state distinct from both parental and acutely drug-treated cells.

Protein signaling analysis by RPPA across parental, day 1, and RTP populations supported the RTP’s transcriptional signature and identified upregulation of proteins mediating EMT/invasive and stress adaptation states (Figure 5E). Conversely, proteins involved in proliferation, translation and lipid homeostasis were downregulated in RTPs. Western blot validation of selected targets confirmed that treatment with RASi rapidly inhibited ERK phosphorylation; however, phospho-ERK started to rebound in WM3506 after 3 days of treatment, whereas it remained suppressed in WM3451-RTPs (Figure 5F). Phosphorylation of AKT was transiently inhibited after one day of treatment. Phosphorylation of S6 at Ser240 was downregulated in both cell lines after one day of treatment with RASi and in the RTPs. Interestingly, NGFR, a classical marker of dedifferentiation and neural crest stem-like state (NCSC) was upregulated in the RTPs. Consistent with the transient response to RASi, PARP cleavage was readily detected during early treatment (1-3 days) but was absent in established RTPs.

To identify therapeutic vulnerabilities associated with the RTP state, we interrogated the DepMap database^41^ with an RTP transcriptional signature comprising the top 50 up- and 50 downregulated genes to score tumor cell lines for similarity to the RTP expression state (Figure S5E). We then queried the PRISM Repurposing Public 24Q2 extended-primary dataset, evaluating 6767 drug profiles across 46 melanoma models^42–44^, to identify compounds preferentially active in lines sharing the RTP transcriptional program. This approach yielded 687 candidate compounds with potential selective activity in RTP-like cells, including 12 compounds that modulate lipid metabolism, particularly pathways controlling lipid synthesis and metabolism (Figure 5G).

### INTRINSIC RESISTANCE AND ADAPTIVE TOLERANCE CONVERGE ON A COMMON PPARα-LIPID-DEPENDENT SURVIVAL STATE

Among the candidates nominated by the PRISM analysis (Figure 5G), PPAR agonists were of particular interest, as PPARα is transcriptionally activated downstream of S6K2 inhibition^29^ (Figures 3G, 4A, Figure S4A), providing a mechanistic link between the persister state and the S6K2–PPARα axis. Therefore, we first asked whether S6K2 sustains the persister state. S6K2 depletion alone produced minimal RTP cell death but significantly enhanced daraxonrasib-induced death (treatment X S6K2 depletion interaction, p < 0.0001; Figures S6A-B), indicating that S6K2 supports tolerance to RASi rather than persister survival.

Given the shared transcriptional state between RTPs and MAPKi-resistant cells, and our data showing that combining the PPARα agonist FNB with DHA mimics S6K2 inhibition^29^ (Figures 4C and S4C), we examined the effect of this combination on RTPs. While RTPs were insensitive to daraxonrasib as monotherapy, treatment with the FNB/DHA doublet or the FNB/DHA + RASi triplet substantially decreased their viability (Figure 6A). Furthermore, the triple combination elicited cell death not only in the RTPs but also in the parental cells (Figure 6B-C). The effect of the triplet in parental cultures reflects eradication of the residual persister fraction that survives RASi by FNB/DHA, consistent with the effect being directed at the persister state, while the RASi targets the bulk population. Importantly this combination did not kill non-transformed human primary fibroblasts (Figure S6C). To assess durability of response, parental cells were treated for 14 days with RASi alone or with the FNB/DHA+ RASi triplet, followed by a 1–2-week drug holiday and retreatment with RASi or the triplet for 3 days (Figure 6D-E). Cultures treated with daraxonrasib alone showed an increase in viable cells following drug withdrawal, consistent with regrowth of a population that reverts to drug sensitivity upon drug removal. In contrast, FNB/DHA + RASi-treated cultures did not recover. The triplet was more effective than RASi monotherapy or the doublet inducing cell death of RTPs grown as 3D-collagen embedded spheroids (Figure 6E). Thus, FNB/DHA + RASi triplet depletes the regrowth-competent persister population that survives RASi monotherapy.

**Figure 6:**
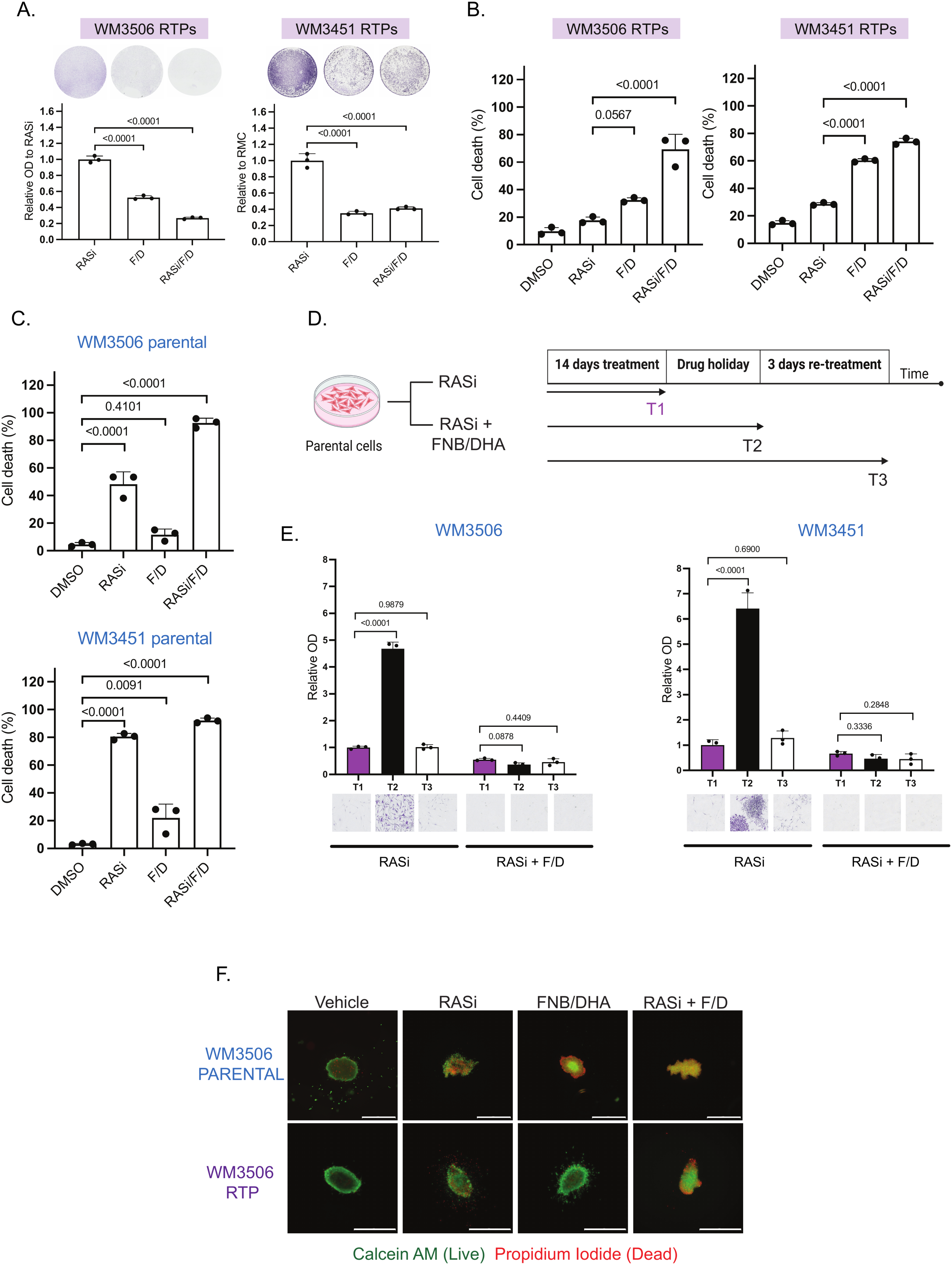
A triple combination of daraxonrasib + FNB/DHA kills RTPs and prevents regrowth. (A) RTPs were treated with RASi (100nM), FNB/DHA (50 µM/7.5 µM), or triple combination for 72 h. Cells were stained with Crystal Violet (top) and relative absorbance quantified (bottom). Data represent mean ± SD; n=3; one-way ANOVA followed by Tukey’s multiple comparisons test within each cell line. (**B-C**) Cell death assessed (AnnexinV/PI) in RTPs (B) or parental (C) cells treated as in (A). Data represent mean ± SD; n=3; one-way ANOVA followed by Tukey’s multiple comparisons test within each cell line and state. (**D-E**) Parental cells treated with RASi (100 nM) alone or in combination with FNB/DHA (50 µM/7.5 µM) for 14 days, followed by drug withdrawal and cultured in drug-free medium for 1-2 weeks (drug holiday). Cells were subsequently rechallenged with RASi or the triplet for 3 additional days (schematics created with BioRender.com) (E) Relative absorbance of cells treated as depicted in (D) stained with crystal violet. Representative images of stained cells shown (bottom). Data represent mean+/- SD, n=3; *p* values calculated by one-way ANOVA followed by Tukey’s multiple comparisons test among time points within each cell line and treatment regimen. (**F**) Representative fluorescent images of parental and RTP spheroids treated with RASi (100 nM), FNB/DHA (50 µM/7.5 µM), or triple combination (5 days). Calcein AM (green; live cells), propidium iodide (red; dead cells), n=3; scale bar, 1000 µm. See also Figure S6.

### FNB/DHA ENHANCES AND PROLONGS THE RESPONSE TO RAS INHIBITORS

Given that RTPs represent a reversible, epigenetically primed state, we next assessed whether they constitute a reservoir from which acquired resistance emerges. Prolonged dose-escalation with RASi yielded resistant derivatives in both cell lines (Figure S6D). Consistent with the heterogenous nature of the two cell lines, biochemical analysis suggested two different mechanisms driving acquired resistance. WM3506 showed downregulation of cyclophilin A as previously reported^15,17,19^, leading to resistance to daraxonrasib, persistent phosphorylation of ERK and S6 but retained sensitivity to MEKi (Figure S6E). In contrast, WM3451 acquired resistance to daraxonrasib by NRAS amplification but preserved cyclophilin A expression (Figure S6E). Although daraxonrasib inhibited ERK phosphorylation, residual pERK remained, and these cells exhibited cross-resistance to MEK inhibition (Figure S6F). Conversely, S6 remained phosphorylated at Ser240, but not Ser235. Consistent with their MAPK-independence, WM3451-ARRi cells which have acquired resistance to daraxonrasib, were sensitive to the triplet (Figure S6G). Notably, collagen-embedded WM3506 RTP-derived spheroids were sensitive to the FNB/DHA + RASi triplet (Figure 6F), identifying a window in which the combination is still effective despite WM3506-ARRi cells being unresponsive (Figure S6G).

We, next asked whether the triple combination could prolong the response to RASi in vivo. Mice bearing *NRAS*-mutant melanoma PDXs were treated with daraxonrasib until tumors regressed from approximately 300 to 100 mm³, then randomized to continue daraxonrasib or switched to the triple combination (Figure 7A). Response to daraxonrasib monotherapy was heterogeneous with nine out of twenty tumors failing to respond to treatment (not shown). Among the tumors that did respond, four of five tumors showed an initial response to monotherapy before ultimately relapsing and resuming growth (Figure 7B). In contrast, switching mice bearing residual daraxonrasib-treated tumors (∼100mm^3^) to triple combination produced sustained responses, including complete regressions in two mice and two mice with significantly reduced endpoint tumor volumes (Figure 7B-D, Figure S7A). Altogether, these findings suggest that combining daraxonrasib with FNB/DHA could enhance durability of response, offering a translationally relevant strategy to suppress residual disease outgrowth following RASi treatment.

**Figure 7:**
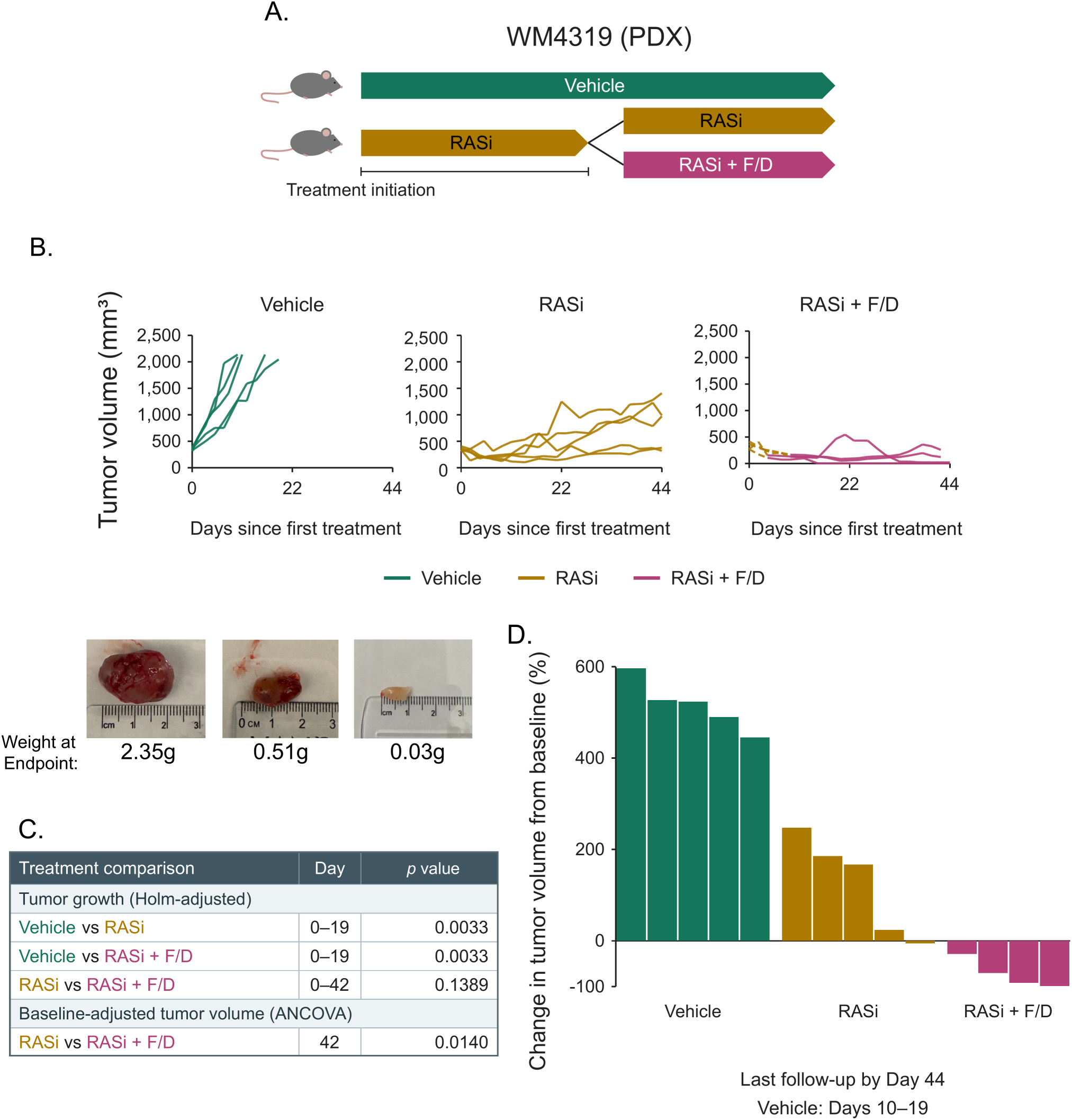
S6K2 blockade prolongs response to RASi in human *NRAS*^Mut^ melanoma PDX. (**A-D**) Schematic depicting experimental design (A). Mice bearing WM4319 PDX (300mm^3^) were treated with 1) vehicle (*n*=5), 2) RASi (*n*=5), or 3) RASi first and then switched to triplet once tumors shrank to ∼100 mm^3^ (*n*=4). (**B-C**) Tumor growth curves for individual mice in each treatment group. Images of representative tumors collected at endpoint are shown. (B) Tumor growth: *p* values calculated using Holm-Bonferonni correction for multiple comparisons. Change in Tumor volume from Baseline vehicle arms to day 19 (endpoint). Day-42 volume: ANCOVA with baseline as covariate, uncorrected (C). (D) Waterfall plot of percent change in tumor volume from baseline. Measurement day is indicated for each animal; mice in the vehicle-treated cohort reached endpoint earlier (d10-19) than mice in the drug-treated cohorts (d44). Each bar represents one mouse See also Figure S7.

Since PDX models lack an intact immune system and RAS inhibition has been reported to engage adaptive immunity in *NRAS*-mutant melanoma^20^, we asked whether the combination retains activity in an immunocompetent model. In this setting, mice bearing *ras*-mutant OSUMMER.1^45^ tumors (∼200mm^3^) were randomized into three treatment cohorts: vehicle, daraxonrasib monotherapy, or upfront FNB/DHA + daraxonrasib triple combination. After 10 days of daraxonrasib monotherapy, mice either remained on monotherapy or were switched to the FNB/DHA + daraxonrasib triplet (Figure S7B). Daraxonrasib monotherapy yielded only a modest growth suppression, with tumors relapsing shortly after initiation. Upfront treatment with triple combination initially suppressed growth; however, tumors eventually rebound (Figure S7C). Sequential treatment first with daraxonrasib monotherapy for 10 days, followed by the triplet regimen led to better tumor growth control (Figure S7B-F). Together, these studies show that pharmacological PPARα engagement improves the effects and durability of RAS inhibition, both in residual tumors that persist after treatment and in tumors that progress on treatment.

## DISCUSSION

RAS(ON) multi-selective inhibitors (RASi) have shown clinical activity in RAS-mutant tumors, and daraxonrasib is approved for metastatic pancreatic adenocarcinoma^46^. *NRAS*-mutant melanoma, for which no targeted therapy is approved, is a candidate for this drug class. However, intrinsic and acquired resistance may limit durable responses. Here, we identify the S6K2–PPARα subnetwork as a shared vulnerability in intrinsically resistant *NRAS*-mutant melanoma and RASi-tolerant persisters (RTPs). Targeting this axis sensitizes melanoma to RASi and impairs persister-mediated tumor regrowth.

*NRAS*-mutant melanoma remains difficult to treat. Although immune checkpoint inhibitors (ICIs) are standard of care, approximately half of all melanoma patients fail to derive meaningful benefit. Moreover, patients with *NRAS*-mutant disease who progress on ICIs have no approved second-line treatment. Although MEK inhibitors (MEKi) have been evaluated, as MAPK signaling is a major downstream RAS effector, they have shown limited activity in this population and are often poorly tolerated^12,47–49^.

Multi-selective RAS(ON) inhibitors bind GTP-loaded RAS and prevent its interaction with downstream effectors. Recent preclinical studies support their activity in melanoma models and the tractability of *NRAS*^Q61K/R/H^ mutations^11,19,20^. Objective responses have also been reported in a small number of patients with *NRAS*-mutant melanoma enrolled in the ongoing Phase I trial (NCT05379985)^12,19,20^.

Foth and colleagues identified *PPIA* mutations as genetic mechanisms of resistance to RASi monotherapy^15,16,19^. *MAP2K1* mutations were also identified in a patient with melanoma before treatment with daraxonrasib^19^. In preclinical melanoma models, RAF mutations, including BRAF^V600E^ and RAF1^S257L/S259F^, can bypass RAS inhibition. Combining daraxonrasib with MEK inhibition overcomes RAF-driven resistance^50^.

Whether non-genetic mechanisms also limit RASi response in melanoma remains unknown. We found that *NRAS*-mutant melanoma cells intrinsically resistant to MEK or ERK inhibitors were uniformly cross-resistant to daraxonrasib despite lacking *MAP2K1* or *PPIA* mutations. This suggests that primary resistance can reflect broader dependence on the RAS/MAPK pathway, rather than dependence on a specific inhibited node. It also suggests that targeting parallel survival pathways may be needed to overcome resistance.

Indeed, S6K2 emerged as such a dependency. This effect was paralog-specific: S6K1 blockade had no effect, while pan-S6K inhibition was not cytotoxic. We identified CD02 as an S6K2-selective small molecule inhibitor that closely mimicked genetic S6K2 depletion, thereby validating S6K2 as a vulnerability in MAPKi-resistant *NRAS*-mutant melanoma. However, CD02’s low potency and chemical properties, including its reduced potency in the presence of strong reducing agents, preclude further development. Instead, fenofibrate (FNB), a clinically used PPARα agonist, combined with DHA as a source of polyunsaturated fatty acids (PUFAs), sensitized MAPKi-resistant melanoma cells to daraxonrasib. The signaling effects elicited by FNB/DHA resembled those of CD02, supporting downstream targeting of the S6K2-PPARα subnetwork as a more immediate translational strategy.

Intrinsic resistance is only one route to RASi failure. Residual tumor cells can survive an initial response and seed tumor regrowth. Lentiviral barcoding showed that RTPs arose from a pre-existing, slow-cycling, reversible state rather than being induced by treatment. These cells were present before treatment and selected during daraxonrasib exposure. A screen based on their transcriptional signature independently nominated FNB as a candidate compound with selective activity for the RTP state, converging on the S6K2-PPARα axis identified in intrinsically resistant melanoma.

S6K2 depletion did not kill RTPs; instead, targeting the S6K2-PPARα subnetwork impaired their ability to tolerate daraxonrasib. Thus, the axis appears to obliterate a tolerance mechanism rather than directly eliminate RTPs. Continued treatment with RASi nevertheless led to acquired resistance through heterogeneous mechanisms. Once resistance is established, mechanisms diverge, making response to any single salvage strategy unpredictable, by contrast RTPs converge on a shared dependency. Therefore, targeting the RTP state before resistance diversifies represents a broader, more effective therapeutic strategy.

Although RTPs pre-existed, sequential dosing outperformed upfront combinations in vivo, possibly because persister cells become the limiting population only after the bulk tumor responds. Whether this schedule is superior remains to be further validated.

PPARα-driven fatty-acid oxidation (FAO) has been implicated in tolerance to MAPK inhibition in *BRAF*-mutant melanoma; blocking flux through ACOX1 or CPT1A impaired melanoma-cell survival and persister-cell emergence ^39,51^. Our finding that PPARα agonism can sensitize RTPs may seem inconsistent with those results. However, those studies targeted downstream metabolic enzymes rather than PPARα itself, and restricting pathway flux may differ from modulating its transcriptional regulator. The effects of lipid oxidation may also depend on its level: moderate flux could support survival, whereas excessive activation could generate lipid peroxides and reactive oxygen species faster than cells can clear them. Consistent with this possibility, PPARα-agonists elicited an NRF2-dependent antioxidant response in RTPs that was insufficient to prevent cell death. Whether this difference reflects melanoma genotype, treatment context, or both remains unknown.

Melanoma minimal residual disease (MRD) is characterized by substantial cellular heterogeneity, comprising multiple coexisting drug-tolerant states with distinct transcriptional and metabolic programs that lead to eventual tumor relapse^52,53^. In *BRAF*-mutant melanoma, a quiescent neural crest stem cell-like (NCSC) state with an RXRG-driven program emerges during BRAF/MEK inhibition; RXR antagonism reduces this state and delays resistance^52^. While PPARα also signals canonically with RXR, our results do not establish that the dependency in *NRAS*^Mut^ melanoma, is the same as the RXRG-driven NCSC program. Because our signature was derived from bulk RNA sequencing, single-cell analysis will be needed to determine whether it marks a distinct RTP state. This is relevant to reports that P2RX7 is transiently induced early on treatment of *NRAS*-mutant melanoma and downregulated as cells resume proliferation^54^.

Our analysis focused on tumor-intrinsic effects and does not establish whether immune cells contribute to RASi tolerance. RAS inhibition can increase MHC class I and II, PD-L1, and CD4+ and CD8+ T-cell infiltration, with antitumor responses that depend on adaptive immunity^11,55^. Conversely, treatment escape has been associated with MHC class I loss, reduced T-cell infiltration, and accumulation of myeloid-derived suppressor cells^20^. Defining immune or tumor cell extrinsic contributions to RASi tolerance will be important, particularly for future combinations of RAS inhibitors and immunotherapy.

In sum, we have identified the S6K2–PPARα subnetwork as a shared vulnerability associated with RASi tolerance and resistance in *NRAS*-mutant melanoma. Although our preclinical 3D and PDX models closely mimic human melanoma^56^, validation in patient samples remains outstanding as tumor biopsies are not yet available. Nonetheless, our findings support prospective evaluation of this combination strategy to improve RASi-based treatment of *NRAS*-mutant melanoma.

## Supplemental Figure Legends

**Figure S1, Related to Figure 1:**
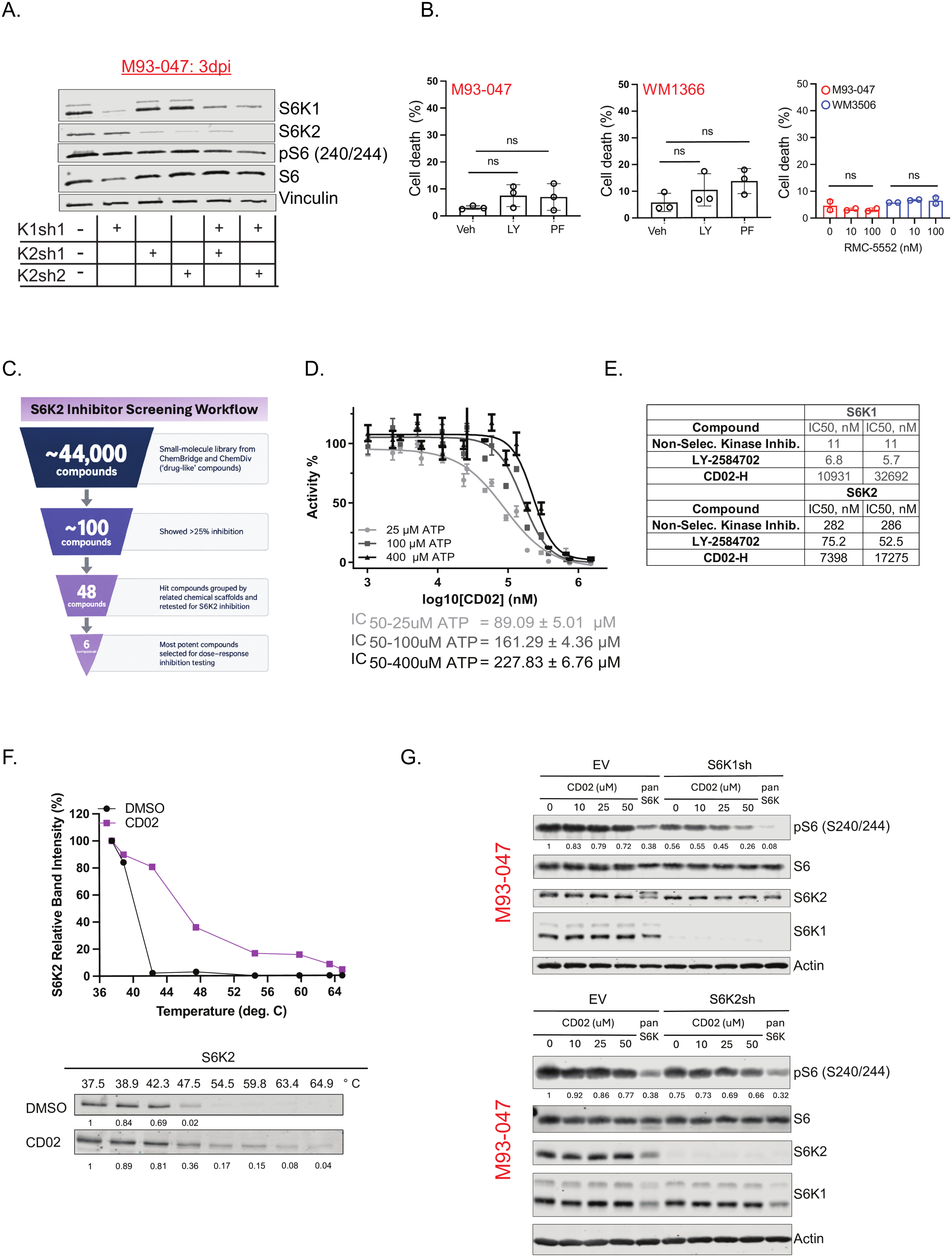
Identification and Characterization of the S6K2i CD02. (A) Immunoblot analysis of M93-047 cells 3 days post-infection (dpi) with S6K1 shRNA, S6K2 shRNA, or both, as described in Fig. 1D. (B) Cell death assessed by AnnexinV/PI positivity in MAPKi-resistant cells (M93-047, WM1366) treated with DMSO (Veh), panS6Ki LY2584702 (LY; 10 µM), or S6K1i PF4708671 (PF;10 µM) for 72 h or increasing doses of mTORC1i (RMC-5552) (C) Schematics of chemical library screen and hit-selection workflow used to identify S6K2 inhibitors. (D) ATP-dependent inhibition of S6K2 activity by CD02. Dose-response curves were generated to assess ATP competition. (E) Competitive kinase binding assay. IC50 values were calculated for a non-selective kinase inhibitor, pan-S6K inhibitor (LY-2584702), or S6K2 inhibitor (CD02) for S6K1 and S6K2. (F) Cellular Thermal Shift Assay (CETSA) performed in M93-047 cells 24 h post-treatment with CD02 (50 µM). Immunoblot show % S6K2 band intensity of CD02 treated cells relative to vehicle control. (G) M93-047 cells were transduced with empty vector (EV), S6K1shRNA (top) or S6K2shRNA (bottom). Transduced cells were treated with increasing concentrations of CD02 or the pan-S6K inhibitor LY-2584702 (10 µM) for 24 h and analyzed by immunoblotting. Numbers depicted under the pS6 blot indicate densitometric quantification of pS6 normalized to Actin and expressed as fold change relative to vehicle control (0).

**Figure S2, Related to Figure 2:**
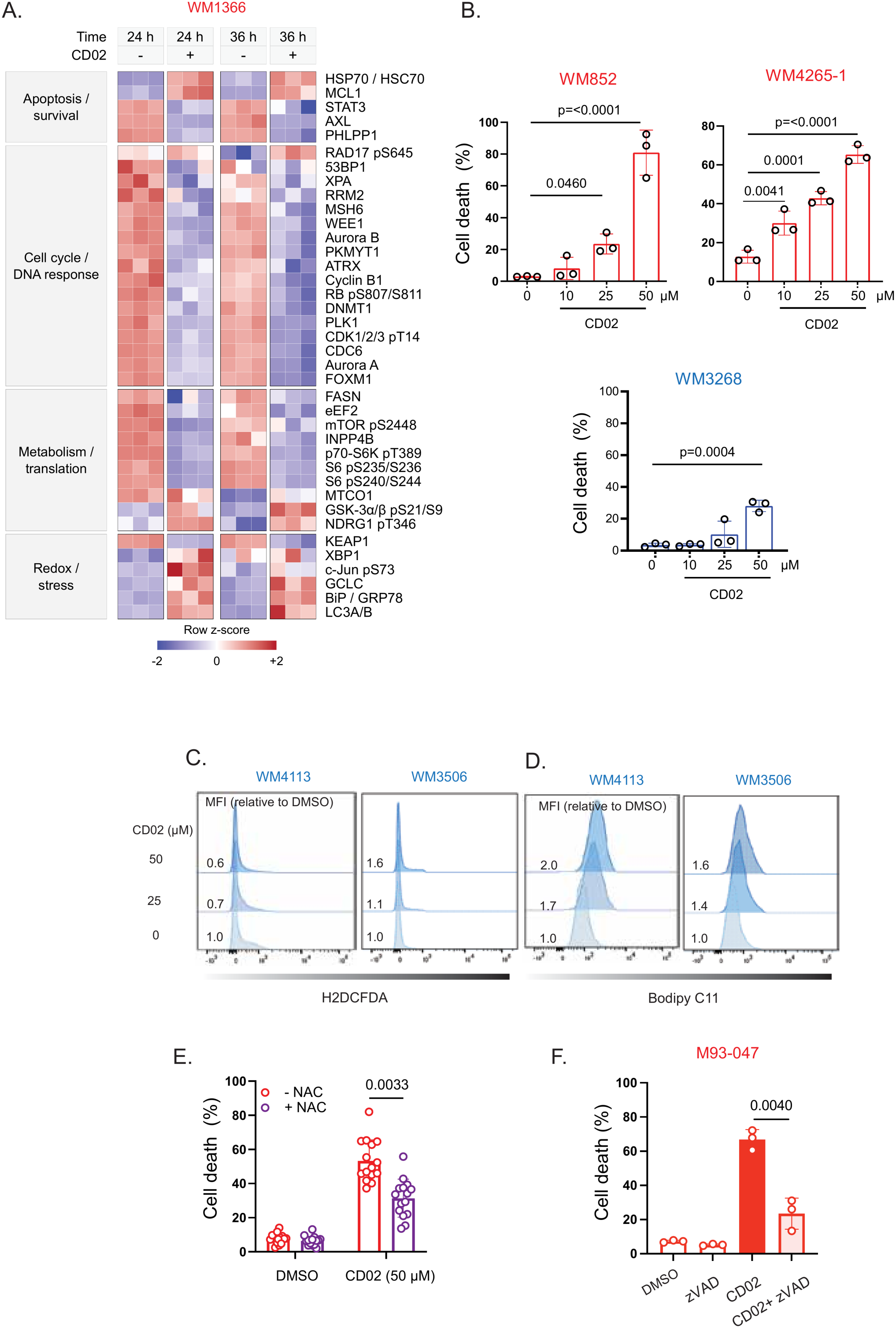
CD02 induces cell death in MAPKi-resistant cells by perturbing lipid and redox homeostasis. (A) Heatmap of RPPA data from WM1366 cells treated with DMSO (-) or CD02 (50 µM (+)) for 24 or 36 h, as in Figure 2A. Differentially abundant proteins and phosphoproteins were identified separately for WM1366. *n* = 3 per condition. (B) Cell death assessed by AnnexinV/PI positivity in MAPKi-resistant (WM852, WM4265-1) and MAPKi-sensitive (WM3268) cells treated with vehicle (DMSO; 0) or increasing concentrations of CD02 for 72 h. Data shown are mean ± SD; *n*=3; one-way ANOVA followed by Dunnett’s multiple comparisons test. (**C** and **D**) MAPKi-sensitive (WM4113, WM3506) cell lines were treated with DMSO or increasing concentrations of CD02. ROS [H2DCFDA; (C)] and lipid peroxidation [BODIPY C11; (D)] were assessed 48 h post-treatment by flow cytometry. Representative histograms of three independent experiments (*n*=3) showing mean fluorescence intensity (MFI) relative to DMSO control. (E) Pooled data from MAPKi-resistant cells (M93-047, WM1366, WM1361a, WM852, WM4265-1) pretreated with 1 mM N-acetyl cysteine (NAC) for 24 h and then treated with CD02 (50 µM) for 48 h. Cell death was analyzed by AnnexinV/PI positivity. Graph shows mean ± SD (*n*=3). For each MAPKi-resistant cell line, cell death was averaged across three replicates. The averages were compared between the −NAC and +NAC conditions using an unpaired, two-tailed Student’s *t*-test (*n* = 5 cell lines). (F) MAPKi-resistant M93-047 cells were pretreated with vehicle (DMSO) or the pan-caspase inhibitor zVAD (20 µM) for 48 h and then treated with the indicated compounds for 24h (CD02, 50 µM). Cell death was assessed by AnnexinV/PI positivity. Data are shown as mean ± SD (*n* = 3); each dot represents an independent experiment. Groups were compared using an unpaired, two-sided *t*-test.

**Figure S3, Related to Figure 3:**
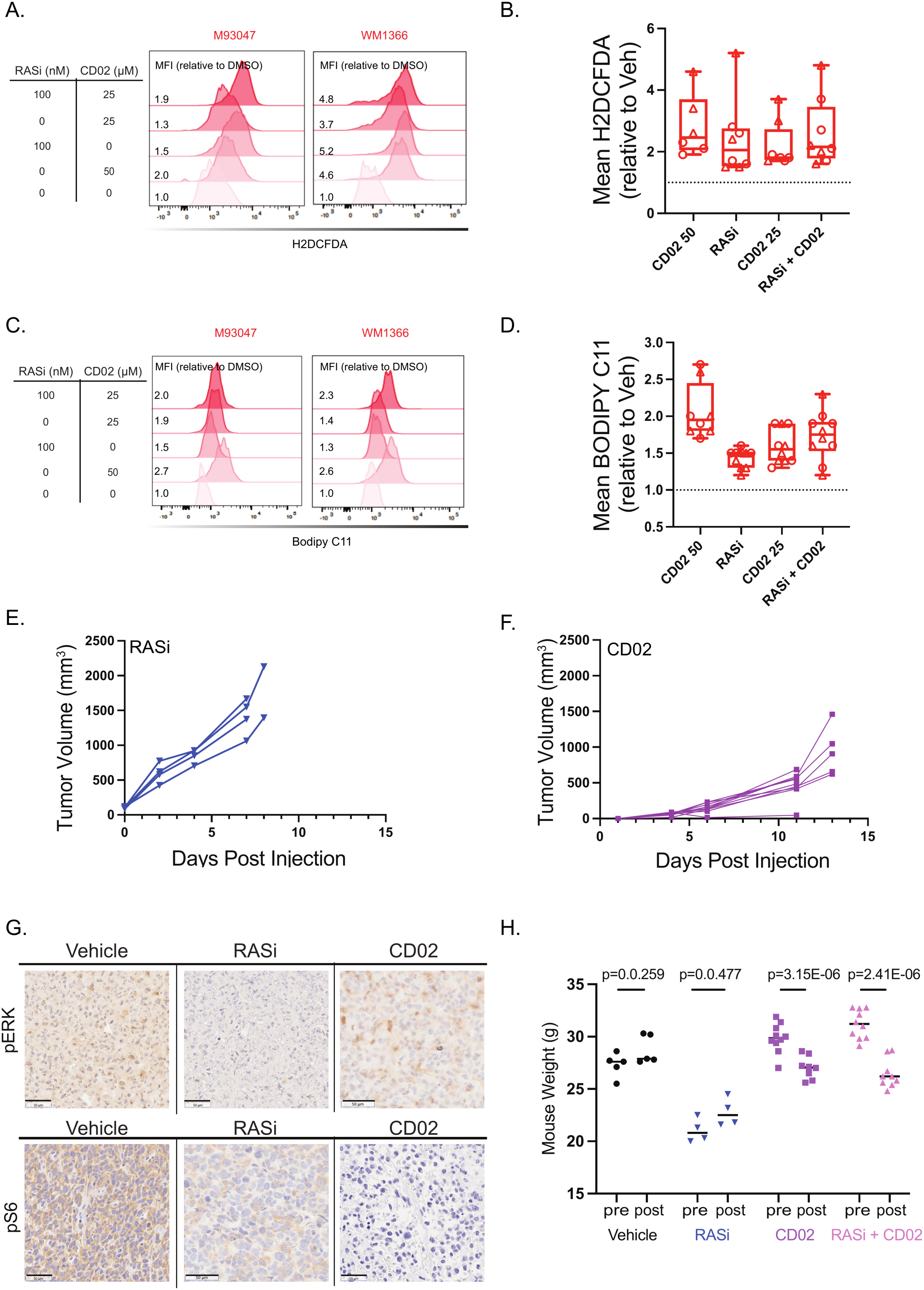
CD02 induces cytotoxicity and tumor growth inhibition. (**A-D**) ROS [H2DCFDA] (A-B) or lipid peroxidation (C-D) assessed in MAPKi-resistant cells after 48h of treatment with the indicated compounds. (C, D) Box and whisker plots of pooled data for MAPKi-resistant cell lines [(M93-047 (circle), WM1366 (triangle)] treated with DMSO, RASi (100nM), CD02 (25 or 50 µM), or CD02 (25 µM) + RASi (100nM) for 48 h. Median, upper quartile, and lower quartiles are shown. Data are from four independent biological replicates. **(E** and **F**) Mice bearing established MAPKi-resistant M93-047-derived subcutaneous tumors (50mm^3^) were treated with RASi (daraxonrasib, 25mg/kg) n=4 (E), or S6K2i (CD02, 35mg/kg) n=10 (F). (G) Tumors from E and F were collected 12 days post-treatment and analyzed by immunohistochemistry for pERK and pS6. Representative images are shown; scale bars; 50 µm. (H) Pre- and post-treatment weights of mice from Figure 3F and Figure S3E-F; *p*-values were calculated with paired Students *t*-test for each group independently.

**Figure S4, Related to Figure 4:**
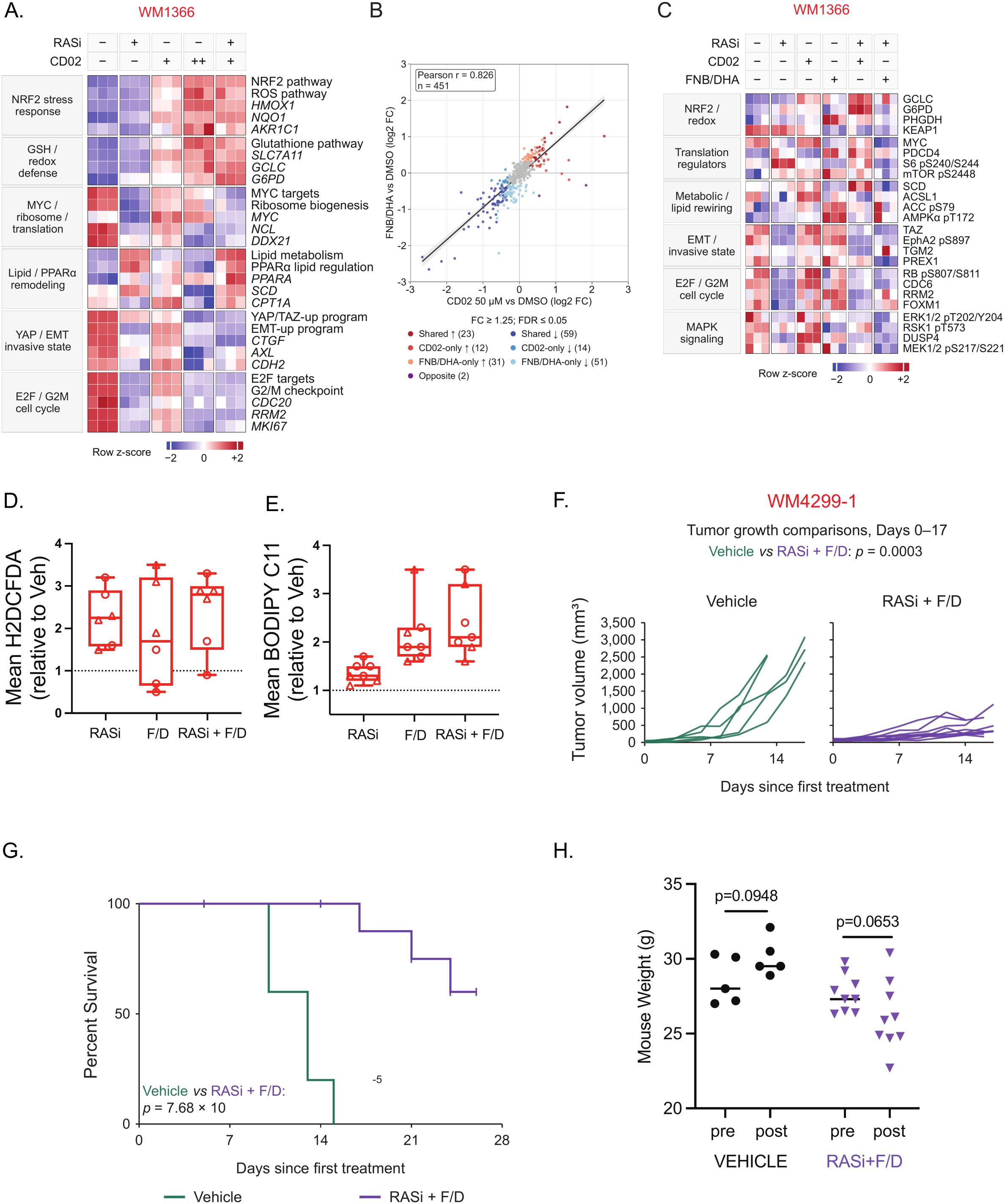
A triple combination of daraxonrasib with FNB/DHA drives anti-tumor responses. (A) Heatmap of RNA-seq data from WM1366 cells treated with DMSO, RASi (100 nM), CD02 (25 or 50 μM), or the combination of RASi (100 nM) and CD02 (25 uM) for 24 h. Single-sample gene-set enrichment analysis (ssGSEA) scores and variance-stabilized expression values are shown for genes grouped by biological process, using the same genes and gene sets as in Fig. 4A. Colors indicate row-wise *z*-scores; *n* = 3 per condition. (B) Correlation of RPPA log_2_ fold changes relative to DMSO in M93-047 cells treated for 24 h with CD02 (50 μM) or FNB/DHA (50 μM/3.75 μM). Each point represents one antibody readout (451 readouts; Pearson’s *r* = 0.826). Line, shading, and response categories are defined as in Fig. 4B; category counts are shown in parentheses. (C) RPPA heatmap of data from WM1366 cells treated for 24 h with DMSO, RASi (100 nM), CD02 (25 μM), FNB/DHA (50 μM/3.75 μM), RASi (100 nM) and CD02 (25 μM), or RASi (100 nM) and FNB/DHA (50 μM/3.75 μM). Differentially abundant proteins and phosphoproteins identified for WM1366 are grouped by biological process. Colors indicate row-wise z-scores of normalized log_2_ RPPA signals; n=3 per condition. (**D** and **E**) (D) ROS [H2DCFDA] and (E) lipid peroxidation [BODIPY C11] assessed 48 h post-treatment by flow cytometry. Box and whisker plots of pooled data for MAPKi-resistant [(M93-047 (circle), WM1366 (triangle)] (*n*=2) cell lines treated with DMSO, RASi (100nM), FNB/DHA (50 μM /5.6 μM) or triple combination for 48 h. Median, upper quartile, and lower quartiles are shown. Data are from four independent biological replicates. (**F** and **G**) WM4299-1 PDX treated with Vehicle or FNB (200mg/kg)/DHA (300mg/kg) + RASi (25mg/kg) triplet. (F) tumor growth curves with *p* values calculated using Holm-Bonferonni correction for multiple comparisons. (G) Kaplan Meyer curves of mice followed from (F) until tumors reached predetermined volume (1000mm^3^). *p* values were calculated using log-rank (Mantel-Cox) test. (**H**) Pre- and post-treatment weights of mice from Fig S4G; *p*-values were calculated with paired Students *t*-test for each group separately.

**Figure S5, Related to Figure 5:**
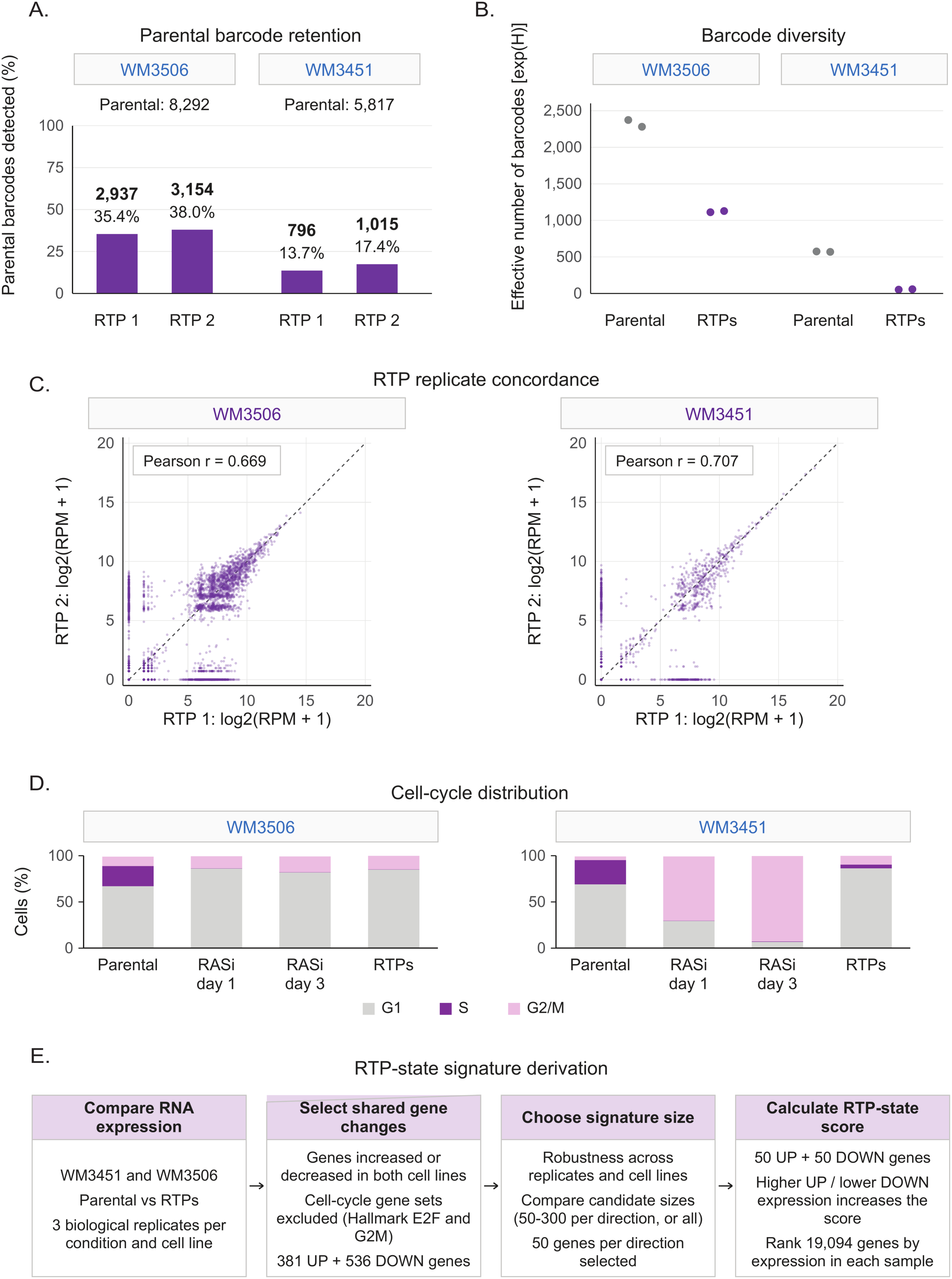
RTPs are pre-existing in MAPKi-sensitive models. (A) Counts and percentages of pretreatment-filtered parental barcodes detected in each RTP culture. Percentages are relative to the total parental barcodes detected. Bars represent individual cultures; retention reflects barcode detection (not cell survival). (B) Barcode diversity in parental cells and RTPs, expressed as the effective number of barcodes [exp(H)]. Shannon entropy (H) was calculated using natural logarithms from within-sample relative abundances of retained barcodes. Each dot represents one sample. (C) Scatterplots depict barcode abundance as log₂(RPM + 1) in two independently treated RTP cultures. All pretreatment-filtered barcodes are included, including those undetected in both cultures. Pearson’s r is indicated; dashed lines indicate equal abundance. (D) Cell-cycle distributions in parental cells treated with vehicle or RASi for 1 or 3 days, and RTPs). Stacked bars show mean percentage of cells in G1, S, and G2/M for each cell line and condition (n = 3)]. Percentages are relative to the single-cell gate and were not renormalized to 100%. (E) Schematic depicting RTP-state signature derivation from RNA-seq of parental and RASi-treated RTP cultures (WM3451 and WM3506; n=3 biological replicates per condition and cell line). Genes required concordant regulation in both cell lines, threshold DESeq2 testing (|log_2_ fold change|>1;Benjamini-Hochberg q≤0.05), and |shrunken log_2_ fold change|≥1. Hallmark E2F-target and G2M-checkoint genes were excluded. Candidates were ranked by the smaller absolute effect across cell lines. Robustness across replicates and cell lines guided selection of 50 upregulated and 50 downregulated genes. Scores use within-sample expression ranks.

**Figure S6, Related to Figure 6:**
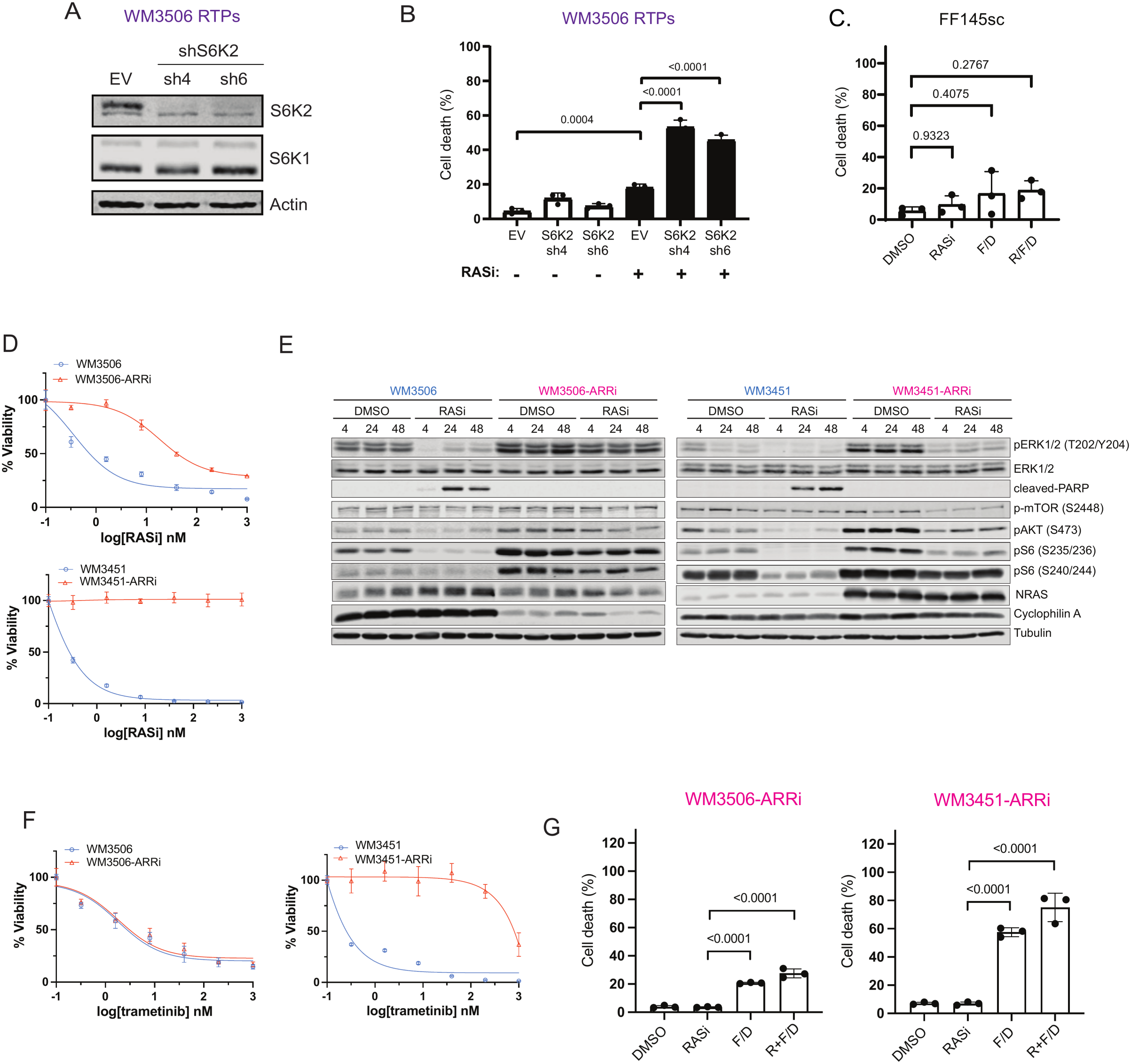
Triple combination therapy kills RTPs. (**A-B**) WM3506 RTPs were transduced with empty vector (EV) or two different S6K2 shRNAs (sh4 and sh6). (A) Immunoblot analysis of transduced cells 7 days post-infection. (B) Cell death assessed by AnnexinV/PI positivity in transduced WM3506 RTPs treated with DMSO (-) or RASi (100nM; +). Data are from three independent biological replicates. Statistical significance was determined by two-way ANOVA followed by Tukey’s multiple comparisons test across all 15 pairwise comparisons (S6K2 knockdown × RASi treatment interaction in WM3506 RTPs, p=1.66 × 10^-6^). (C) Cell death assessed (AnnexinV/PI positivity) in human primary fibroblasts (mean ± SD; *n*=3) treated with RASi (100 nM), FNB/DHA (50 μM/3.75 μM), or triple combination. *P* values calculated by one-way ANOVA followed by Tukey’s multiple comparisons test. (D) Cell viability assessed by CellTiterGlo in NRAS-mutant melanoma parental (blue) and isogenic cells with acquired resistance to RASi (WM3506-ARRi, WM3451-ARRi; red). (E) Immunoblot analysis of parental and cells with acquired resistance to RASi treated with DMSO or daraxonrasib (RASi) for 4, 24 and 48 h. (F) Cell viability assessed by CellTiterGlo in NRAS-mutant melanoma parental (blue) and isogenic cells with acquired resistance to RASi (WM3506-ARRi, WM3451-ARRi; red) treated with increasing concentrations of the MEKi trametinib for 72 h. (G) Cell death assessed by AnnexinV/PI positivity in WM3506 and WM3451 cells with acquired resistance to daraxonrasib (WM3506-ARRi, WM3451-ARRi; mean ± SD; *n*=3) treated with RASi (100 nM), FNB/DHA (50 μM/7.5 μM), or triple combination. *P* values calculated by one-way ANOVA followed by Tukey’s multiple comparisons test within each cell line.

**Figure S7, Related to Figure 7:**
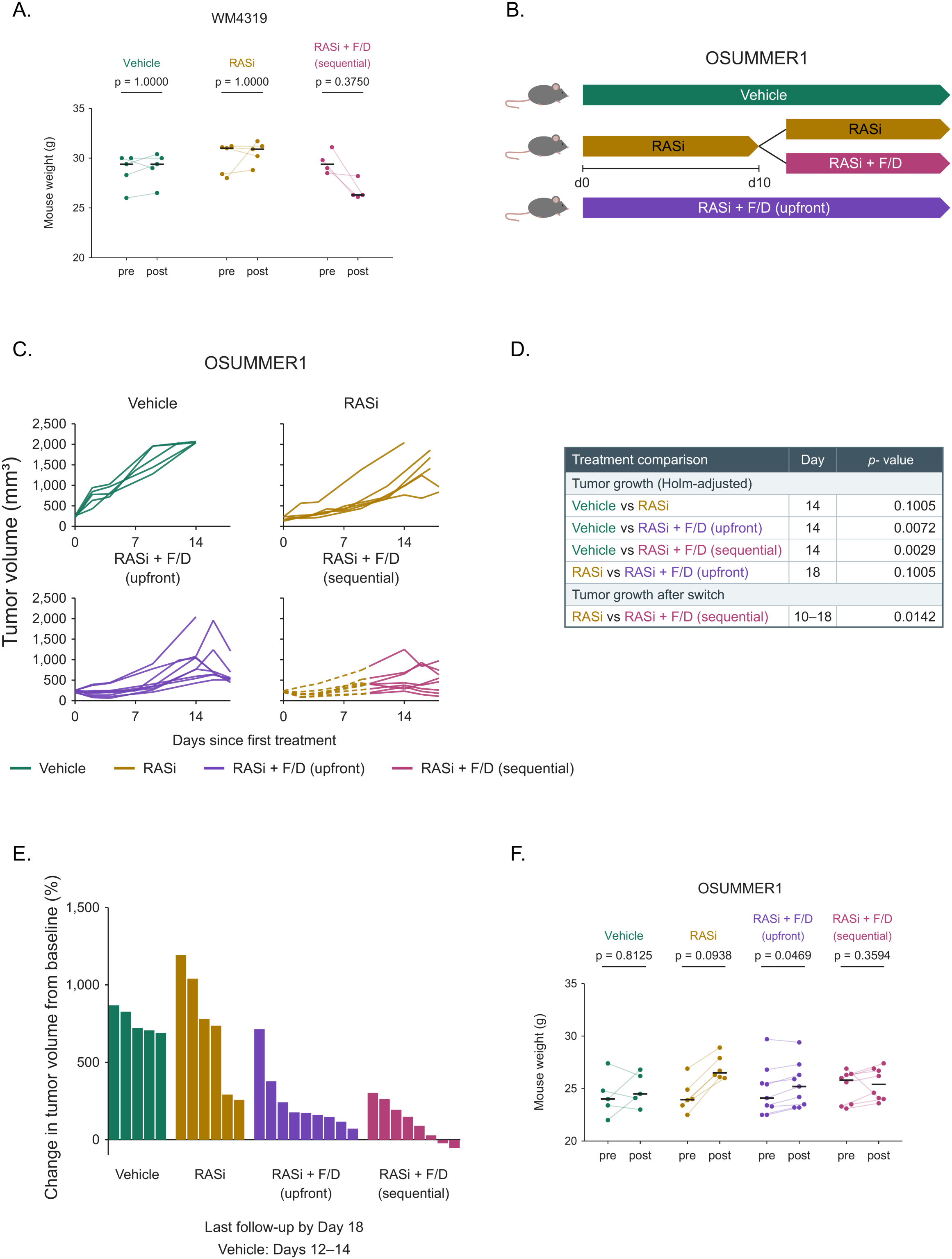
FNB/DHA prolongs RASi response in *NRAS*^Mut^ melanoma mouse models. (**A**) Pre- and post-treatment weights of mice from Fig S7A; *p*-values were calculated with paired Students *t* test for each group independently. (**B-E**) Schematic depicting experimental design (B). C57Bl/6j mice bearing established syngeneic OSUMMER.1 tumors (200 mm^3^) were randomly assigned to 4 different treatment groups: 1) vehicle (n=5), 2) RASi (25mg/kg) (n=6), 3) RASi (25 mg/kg) + FNB (0.15%w/w)/DHA (300mg/kg) (up front triplet, n=9), or 4) RASi monotherapy for 10d, followed by RASi + FNB/DHA (sequential triplet n=8). Mice from (B) were followed until tumors reached a predetermined volume (1500mm^3^). (**C**) Tumor growth curves for individual mice in each treatment group. (**D**) Tumor growth: *p* values calculated using Holm-Bonferonni correction for multiple comparisons. (**E**) Waterfall plot of percent change in tumor volume from (C) treatment initiation at each animal’s final measurement. Measurement day is indicated for each animal; vehicle-treated animals reached endpoint earlier (d12-14) than drug-treated groups (d18). Each bar represents one mouse; *p* values were calculated using log-rank (Mantel-Cox) test. (**F**) Pre- and post-treatment weights of mice from B; *p*-values were calculated with paired Students *t* test for each group separately.

## RESOURCE AVAILABILITY

All data associated with this study are included in this paper or in Supplemental Figures. Cell lines and PDXs from the Wistar melanoma collection are available from Rockland or via a UBMTA. Requests for additional materials, reagents or further correspondence can be addressed to J.V. The RNA-seq datasets have been deposited into Gene Expression Omnibus (GEO) repositories (GSE355338 for M93-047 and WM1366 cell lines) and GSE355337 (WM3451 and WM3506 cell lines).

## ACKNOWLEDEGEMENTS

We gratefully acknowledge technical support from The Wistar Institute’s Genomics, Molecular Screening and Protein Expression, Histotechnology, Imaging, Flow Cytometry, and Animal Shared Core Facilities. OSUMMER.1 mouse cells were a gift from Heewon Yang (Columbia University). We thank Joseph Salvino and Adi Narayana Reddy Poli for synthesizing the non-selective kinase inhibitor AP-10-207 and Joel Cassel for invaluable assistance with experimental design, execution, and technical advice.

This work was supported by grants from NIH R01CA268510 (J.V), P50CA261608 and U54CA224070 (J.V and M.H); DoD HT94252310914 (J.V); the Melanoma Research Alliance, The V Foundation for Cancer Research (J.V) and Dr. Miriam and Sheldon G. Adelson Medical Research Foundation (M.H). MDB was supported by AICF postdoctoral fellowship. Funding support for the Wistar Institute core facilities was provided by Cancer Center Support Grant P30 CA010815. The RPPA analysis was performed by the MDACC RPPA core facility with support for shared resources provided by Cancer Center Support Grant CA016672 to MDACC.

## AUTHORS CONTRIBUITIONS

Conceptualization: B.L., R.M., J.V.; Methodology: K.W., D.C.S. (Inhibitor Screen); J.S.B., Z.Z. (Radiometric Assays); R.T., J.L.P. J.D.W. (CD02 synthesis); A.V. (Inhibitor Docking); T.E., C.J.H. S.M.S (Barcoding); M.K., S.L., M.D.B, X.X (Organoids); Y.A.T., S.D.A. (RTP generation and characterization); A.N.G. (ARRi cells generation and characterizion); Statistical Analysis: X.Y., Q.L.; Investigation: B.L., S.D.A., Y.A.T., R.G.S.C., Z.Z., A.N.G., J.S.B., T.E., C.J.H., M.K., S.L., M.D.B., A.V.; Resources: M.H., X.X., S.M.S.; Writing-Original Draft: B.L., J.V.; Review and Editing: A.N.G., A.V., J.D.W., R.M. J.S.B., Z.Z. All authors reviewed and approved manuscript.

## METHODS

### Experimental models

#### Patient-derived organoids and xenografts

Patient derived tumors were obtained from individuals diagnosed with *NRAS*-mutant melanoma who underwent surgical resection. PDX models were profiled with whole-exome sequencing (WES), RNA sequencing (RNA seq), and reverse phase protein array (RPPA).

### Cell lines and culture

Human melanoma cell lines were grown in RPMI 1640 supplemented with 5% fetal bovine serum. Mouse melanoma cell lines and 293T cells were grown in RPMI 1640 supplemented with 10% FBS. OSUMMER.1 cells were a gift from Heewon Yang (Columbia University). Cell lines have been authenticated by STR profiling and tested for mycoplasma by MycoAlert Mycoplasma Detection Kit (Lonza LT07-318).

### Mouse models

Mice were housed in groups of five per cage in an AAALAC International-certified facility. NOD/LtScidIL2Rg-null (NSG) mice (6-8 weeks old, ∼25-30g) were procured from the Wistar Institute Animal Shared resource. C57BL/6J mice (6 weeks old, ∼25g) were obtained from Charles River (strain code 027). All animal procedures were approved by the Institutional Animal Care and Use Committee (IACUC) at The Wistar Institute (Protocol #201130).

#### Xenograft/PDX and syngeneic models

For in vivo studies, 5 x 10^5^ or 1 x 10^6^ cells were resuspended in 1:1 RPMI-1640/Vitrogel (Hydrogel Matrix, The Well BIOSCIENCE #VHM01) and implanted subcutaneously into the flanks of male NSG mice. Tumor volume was measured using digital calipers and calculated by length x width^2^/2. Mice in all treatment groups were euthanized when tumors reached the humane endpoint or at the end of study, whichever came first.

For experiments testing CD02, RASi (daraxonrasib; RMC-6236) and FNB/DHA treatment, mice were randomly assigned into experimental groups when tumors reached an approximately volume >50 mm^3^, unless otherwise stated and treated with single agents or combinations. CD02 was formulated in 10% DMSO + 50% polyethylene glycol (PEG) 300 + 60% Phosphate buffered saline (PBS) and administered by Intraperitoneal (IP) injection (35 mg/kg/day). Daraxonrasib was administered by oral gavage (25 mg/kg/day) in 5% DMSO, 20% PEG300, 10% Solutol, 65% H_2_O. Chow laced with FNB (0.15%w/w) (BioServ) was given in combination with DHA (300mg/kg per day) by oral gavage in soybean oil.

### Plasmids and lentivirus production

Packaging plasmids pSPAX2 and pMD2.G (Didier Trono; Addgene plasmid #12260, #12259) were used to transfect 293T cells and produce lentiviral particles. Melanoma cells were transduced with lentivirus and selected with the appropriate antibiotics, as described previously^57^. Short hairpin RNAs used for S6K1 and S6K2 in pLKO.1 (vector): S6K1 shRNA1 (sh5: TRNC0000003162). S6K2 shRNA1 (sh1: TRNC0000000729, sh4: TRNC0000010540) and S6K2 shRNAsh2 (sh6 TRCN0000199513) were procured from the Wistar Institute Mol. Screening facility.

#### Lentiviral transduction of melanoma cells

Melanoma cells were seeded at ∼30% confluence in 6-well or 10 cm dishes 1 day before infection. For infection, 1 mL of viral supernatant and 1 mL 5% RPMI media (6-well) or 2 mL of viral supernatant and 3 mL of 5% RPMI media with 8 µg/mL polybrene was added to the cells. Plates were gently rocked and incubated at 37° C overnight. The following day, media was removed and cells were replenished with 5% RPMI media.

#### Lentiviral transduction for Barcoding

To produce lentivirus, HEK293T cells were transfected near confluency as described^38^ above. Opti-MEM and PEI were combined in one tube, while the barcode library, psPAX2, and VSVG were combined in a second tube. The contents of the tubes were mixed, incubated, and added dropwise to the cells. Viral supernatant was collected and replaced with fresh medium every 5–17 h for a total of six collections. Supernatants were stored at 4°C and filtered through a 0.45-µm pore-size filter.

### S6K2 inhibitor Screen

Recombinant active human S6K2 (residues 1-399 containing a T388E mutation mimicking the activated form of the kinase) expressed in insect cells was used to screen a library of approximately 44,000 compounds using the LANCE Ultra TR-FRET kinase assay (Perkin Elmer). The assay used an S6 peptide substrate (RRRLSSLRA) conjugated to a ULight acceptor fluorophore bead. Substrate phosphorylation was detected using an anti-pS6 antibody conjugated to a europium chelate donor fluorophore, as previously described^58^. Compounds were initially screened at 50 µM and primary hits were identified based on greater than 25% inhibition of S6K2 activity and a three-standard deviation Z-score cutoff. Screening of the ChemBridge and ChemDiv libraries identified ∼100 compounds. Hit compounds were curated into 12 structurally related classes with representative compounds selected for secondary evaluation based on inhibitory activity and structural suitability for chemical development. Compounds were evaluated using a radiometric kinase assay at 0.5, 5 and 50 µM followed by a dose-response analysis of the most promising inhibitors. The six most potent compounds were cross screened against recombinant S6K1 (residues1-421, T412E, co-expressed with PDK1 in insect cells)^35^. CD02 was selected for further characterization based on its preferential selectivity for S6K2 over S6K1. The high-throughput screen was performed at the UPENN high-throughput Screening Core (RRID:SCR_022379).

### CD02 Synthesis

CD02 was prepared as described^66^ with a modification of the published route^68^. Full experimental details and characterization data are included in the STAR methods.

### CD02 Docking

The S6K2 structure was downloaded from AlphaFold^36^. The S6K2 C-terminus structure was truncated at residue S351 to eliminate steric clashes in the ligand binding site. S6K1 PDB structures 3a62, 4L3L, 4RLO, and 4RLP were aligned with the truncated model of S6K2, their ligands (PDB codes 3T3, 5FI, 72B, and STU) extracted and merged into the S6K2 structure. Receptor files were prepared using OpenEye’s Make_Receptor application^37^. The four ligands, 3T3, 5FI, 72B, and STU, were then docked back into each receptor file using OpenEye’s POSIT application. The resulting predicted poses were then compared against the S6K1 binding modes.

### Protein Purification for *in vitro* Kinase Assay

S6K1(1-421 T412E), and S6K2(1-423 T388E, and 1-423 C150Y/T388E) were co-expressed with PDK1 separately. The sf9 pellets were resuspended in 100mL of lysis buffer consisting of 40 mM HEPES (pH 7.9–8.0), 500 mM NaCl, 1mM ATP, 2mM MgCl2, 0.05% Tween-20, 10% glycerol, 10mM β-mercaptoethanol (BME). 1mM PMSF, lysozyme, DNase and 1 EDTA-free protease inhibitor tablet was added during lysis. Cells were lysed for 1 min using 10-s ON and 20-s OFF cycles at 40% amplitude through sonication. The lysate was clarified by centrifugation at 50,000xg for 1h at 4°C. The resulting supernatant was flowed through a gravity-flow column containing pre-equilibrated Ni-NTA resin for 1h. The resin was washed with a lysis buffer containing up to 40mM Imidazole, and the bound protein was eluted with a lysis buffer containing 300mM Imidazole. The eluted protein was concentrated and subjected to size exclusion chromatography (SEC) using a pre-equilibrated Superdex 200 Increase 10/300 column with SEC buffer containing 25 mM HEPES (pH 7), 250 mM NaCl, 2mM TCEP-HCl, 2mM MgCl2, and 5% glycerol. SEC fractions containing the S6K protein were pooled and concentrated for kinase assay.

### Radiometric Kinase Assay

Reactions were performed in a final volume of 20uL containing 20mM MOPS (pH 7.0), 30mM MgCl₂, 360uM S6K substrate peptide (RRRLSSLRA), 0.8mg/mL BSA, 100nM S6K proteins, inhibitor (pre-diluted in 100% DMSO), and ATP/ [γ-³²P]ATP. The final ATP concentration was 100μM in inhibitor assays and was ranging from 25μM to 400μM in ATP-competition assays. The final TCEP concentration was 10μM in inhibitor assays and 2mM in ATP-competition assays. The kinase proteins were preincubated with inhibitor for 5 mins at room temperature before initiating the kinase reaction by addition of the ATP/[γ-³²P]ATP mixture. Reactions proceeded for 1 hour at room temperature with gentle shaking. Each reaction (15μL) was transferred to SVI-P cation exchange paper (P81 replacement) separately and washed with 0.75% phosphoric acid four times to remove unincorporated [γ-³²P]ATP. Radioactivity was quantified by measuring counts per minute (CPM) using a TRI-CARB 4810TR Liquid Scintillation Counter. All experiments were performed in technical triplicates with independent replicates, and IC50 values were determined using Prism.

### Cellular thermal shift assay (CETSA)

CETSA was conducted as previously described^67^ with the following modifications: 24h post treatment (DMSO or 50 µM CD02), cells were washed once with Ca/Mg-free Dulbecco’s phosphate-buffered saline (DPBS, Corning), collected and centrifuged at 1000 rpm for 5 minutes. Supernatant was aspirated, and cells were resuspended in DPBS to a final concentration of 1 x 10^7^ cells/mL. Cell suspensions (50 µL) were heat shocked in PCR tubes at different temperatures (37.5 - 64.9 °C) for 3 minutes using Mastercycler X50 (Eppendorf). Following heat shock, cells were snap frozen in liquid nitrogen for approximately 30 seconds and allowed to thaw at 25 °C for a total of three freeze/thaw cycles. Cell lysates were then centrifuged at 14,000 rpm for 30 minutes at 4 °C. The supernatant was collected and supplemented with Laemmli buffer + 4X BME prior to immunoblotting.

### Kinase Binding Assay

Test compounds were added to low volume, opaque white 384-well plates using the Echo 650 acoustic liquid handler in 100 nL droplets of 100% DMSO. Five microliters of 4 nM GST-S6Kb (SignalChem) pre-bound to anti-GST-Tb HTRF donor antibody (Revvity, 0.5 nM) was added to each well in 10 mM HEPES, pH 7.4, 100 mM NaCl, 5 mM MgCl2, 0.005% Tween20, 5 mM DTT. After 15-30 min pre-incubation, 5 μL of 800 nM AP-10-207 (a non-selective kinase inhibitor) in assay buffer was added to each well. After 60 min, HTRF signal at 520/620 nm was measured on ClarioStar (BMG LabTech). HTRF ratios were normalized to % inhibition where 0% = HTRF signal without test compound, 100% = HTRF signal without S6K.

### Melanoma 3D spheroid and organoid cultures

Melanoma spheroids were generated as previously described with modifications to the collagen mixture: (10% RPMI-1640, 1.5 mg/ml collagen, 10% FBS, and 7.5% NaHCO_3_)^60^. Organoids were established using protocols previously described^61^. Spheroids and Patient-Derived Xenograft Organoids (PDXO) were treated with vehicle (DMSO), 100 nM RASi (daraxonrasib), 100 nM Trametinib, 25 or 50 µM CD02, 50 µM FNB/ 7.5 µM DHA for 5 or 7 days, respectively. Spheroids were stained with Calcein AM/propidium iodide to visualize live/dead cells as previously described^60^ or incubated with CellTiter-Glo 3D Cell Viability Assay reagent (Promega). PDXOs were stained with Hoechst for nuclear staining and for Calcein AM (Live)/BOBO-3 Iodide (Dead) staining per manufacturer’s instructions. Organoid cell death was measured by ((Hoechst stain area/Dead cell stain area)*100) for each organoid; n=10-23.

### Barcode Library and Lentiviral transduction

A lentiviral barcode library was generated as previously described^38^. PuroR was replaced with EGFP-6xMYC-NLS and added a TSO site into the CROPseq-Guide-Puro backbone plasmid (addgene #86708) using In-Fusion (Takara Bio 638909) cloning. The plasmid was linearized and cloned in a 20-nucleotide barcode sequence consisting of NSNW repeats flanked by constant regions using Gibson assembly.

#### Lentiviral transduction for lineage tracing

Following viral titration, WM3451 and WM3506 cells were transduced with the lentiviral barcode library by centrifugation-assisted infection at 600 × g for 25 min in the presence of polybrene (8 µg/mL). Cells were incubated at 37°C for 8 h after centrifugation, washed with DPBS, and supplied with fresh medium. Transduction efficiencies were 1.6% and 2.8% for WM3451 and WM3506, respectively. Cultures were pooled by cell line, and EGFP-positive cells were isolated by fluorescence-activated cell sorting (FACS). For each cell line, 40,000 sorted cells were expanded for approximately 8.5 population doublings. The expanded population was divided into two pretreatment parental aliquots (∼1.5 × 10⁶ cells each) and two separate daraxonrasib treatment cultures (∼6 × 10⁶ cells each). Treatment cultures were grown in the presence of 100 nM daraxonrasib for 14 days to generate RTPs. Parental aliquots and post-treatment RTP cultures were collected separately for genomic DNA extraction.

### Genomic DNA barcode recovery and sequencing

Cells were trypsinized, pelleted, and gDNA extracted using Qiamp DNA mini kit according to the manufacturer’s protocol (Qiagen 51304). Lineage barcodes were amplified using dual index primers and adapters added with NEBNext Ultra II Q5 (NEB M0544L). Multiple 50 μL reactions containing 300 ng of DNA and 500 nM of primer were used to sample 10% of gDNA in each sample. Cycling conditions were: initial denaturation at 98°C for 30 s; 25 cycles of 98°C for 10 s and 65°C for 40 s (combined annealing and extension), and a final extension at 65°C for 5 min. After amplification, libraries were size-selected by double-sided bead cleanup using 0.6X and 1.2X bead-to-sample ratios (Beckman Coulter B23318). Library size was confirmed using BioAnalyzer (Agilent 5067–4626) and library concentration confirmed using Qubit dsDNA High Sensitivity Assay (Invitrogen, Q32854). Libraries were diluted and pooled before sequencing using a AVITI 2x75 Cloudbreak Freestyle low output kit (Element 78093-066) on an Element Biosciences AVITI with 5 cycles on read 1, 145 cycles on read 2, 10 cycles on index 1, and 10 cycles on index 2.

### Immunoblotting

Cells were lysed with RIPA buffer (50 mM Tris-HCl, pH 7.4, 150 mM NaCl, 1% NP-40, 0.5% sodium deoxycholate, 1 mM EDTA, 2.5 mM sodium pyrophosphate, 0.05% or 0.1% SDS) supplemented with sodium vanadate (0.2 mM) and protease inhibitor cocktail (Sigma-Aldrich #11697498001). Immunoblotting was carried out using; primary and secondary antibody as previously reported^60^.

### Immunohistochemistry (IHC)

Tumors were fixed with 10% buffered formalin, embedded in paraffin and cut into 4 µm consecutive sections. Deparaffinized sections were steamed in citrate buffer (pH 6) for 30 min or in DAKO EDTA pressure cooker for 20 min and rinsed in DI water. Samples were treated with 3% H_2_O_2_ for 10 min, rinsed in DI water, washed with TritonX-100 PBS 2X for 5 min each and then washed with 0.3% Triton X-100/PBS for 15 min at room temperature. Samples were blocked with 5% horse serum in PBS for 1h at room temperature, incubated overnight at 4°C with primary antibodies in 4% BSA/PBS (PPARα 1:200; pERK 1:100; Ki67 1:400; pS6 1:1000), and then incubated with secondary antibodies for 30 min at room temperature. All wash steps were performed with 0.5% PBST. Antigens were detected using diaminobenzidine (DAB). Slides were counterstained with hematoxylin. Immunohistochemistry images were acquired using a Nikon 80i upright microscope.

### Cell viability assays

For viability assays, 5,000 cells per well were seeded in 96-well plates and treated with RASi (daraxonasib) or MEKi (Trametinib). Viability was measured after 72h using CellTiter-Glo (Promega).

For resazurin assays, 3,000 cells were seeded in 96-well plates every 2 days and treated the following day with 100 nM RASi. This procedure was repeated over an 18-day period. At the experimental endpoint, cells were incubated with resazurin (50 µM) for 3 h, and absorbance measured at 545/590 nm.

For crystal violet assays, 350,000 cells per well were seeded in 12-well plates or 150,000 cells per well in 24-well plates and treated with 100 nM RASi, 50 µM FNB/7.5 µM DHA, or triple combination. Cells were stained with Crystal violet (0.5%) and imaged using Nikon Ti Automated Inverted microscope, in triplicate. Representative images of crystal violet stained colonies are shown. Crystal Violet stain was eluted in 0.1 M sodium citrate in 50% (v/v) ethanol, and absorbance read at 590 nm,

### Cell death assay

Cells were harvested, washed once with PBS, and stained with AnnexinV-APC and Propidium Iodide (PI) (15 min at room temperature) following established procedures^60^.

### Measurement of ROS and lipid peroxidation

Melanoma cells were harvested using trypsin, washed with PBS, and incubated with 10 mM H2DCFDA (2’,7’-dichlorodihydrofluorescein diacetate) in PBS for 25 min at 37°C. Cells were washed once with PBS, and incubated in phenol red-free growth medium for 10 min at 37°C and analyzed by flow cytometry. For lipid peroxidation, cells were harvested and incubated with 5 mM BODIPY C11 in growth medium for 30 min at 37°C. Cells were washed 5 times with PBS and analyzed by flow cytometry (Symphony A3 flow cytometer). Data analyses were performed using FlowJo software.

### RNA extraction and sequencing

Samples were submitted to Plasmidsaurus for library preparation and sequencing in DNA/RNA Shield (Zymo Research) or as purified total RNA using PureLink RNA Mini Kit (Thermo Fischer Scientific, cat. No.12183025) according to the manufacturer’s protocol. WM1366 RNA sequencing was performed by LC Sciences using stranded poly(A)-selected, paired-end libraries.

#### RNA-seq analysis and visualization

Reads were aligned locally to GRCh38 using STAR v2.7.11b and GENCODE v49 annotation. Plasmidsaurus libraries were deduplicated using their 14-nucleotide unique molecular identifiers (UMIs) with UMICollapse, grouping reads by mapping position and strand and applying directional collapsing with a maximum Hamming distance of one. LC Sciences libraries were not deduplicated. Gene-level counts were generated using featureCounts with forward-stranded counting for Plasmidsaurus libraries and reverse-stranded fragment counting for LC Sciences libraries. Only primary, uniquely mapped alignments were counted; reads ambiguously assigned to multiple genes were excluded.

Counts were analyzed in R using DESeq2. Ensembl identifiers were mapped to gene symbols using EnsDb.Hsapiens.v86; protein-coding and long noncoding RNA genes were retained and counts mapping to the same symbol were summed. Genes with at least 10 total counts across the samples included in each model were retained. Models incorporated treatment groups or combined cell-line–treatment groups, with contrasts evaluated within each cell line using Wald tests. Benjamini–Hochberg-adjusted p values ≤0.05 were considered significant.

Expression values underwent blind variance stabilization using DESeq2. Single-sample gene-set enrichment analysis (ssGSEA) was performed using GSVA and MSigDB human gene sets (v2025.1). Gene-expression values and ssGSEA scores were grouped by biological process and standardized to row z-scores across displayed samples within each cell line. Differences in normalized ssGSEA scores were tested before row standardization using two-group limma models with robust empirical-Bayes moderation and a variance trend based on the square root of effective gene-set size. P values were adjusted using the Benjamini–Hochberg method within each full gene-set collection, comparison, and cell line, with FDR ≤0.05 considered significant.

### RTP signature and drug response analysis

UMI-deduplicated gene counts, processed as described above, were used to derive an RTP-state transcriptional signature from WM3451 and WM3506 cells, with three biological replicates each of parental and established RTP cells per line. Analysis was restricted to a fixed background of 19,094 protein-coding genes with unambiguous HGNC-based Ensembl-to-Entrez mappings, corresponding DepMap expression measurements and positive union-exon lengths. Differential expression was fitted separately for each cell line using DESeq2 v1.52.0. Moderated estimation of fold change and dispersion for RNA-seq data with DESeq2^64^ with cell state as the design variable. Genes with at least 10 counts in at least two training samples were retained. In each cell line, eligibility required a Benjamini-Hochberg-adjusted p≤0.05 for the two-sided test of an absolute log_2_ fold change greater than 1, an absolute ashr-shrunken log_2_ fold change^65^. Genes were then required to have concordant direction in both cell lines. Genes in the MSigDB Hallmark E2F_TARGETS or G2M_CHECKPOINT sets^66^ were excluded. Eligible genes were ranked separately by direction using the smaller absolute shrunken fold change across the two lines, with ties resolved by the mean absolute effect and then stable gene identifier.

Candidate sizes of 50, 100, 200 and 300 genes per direction, and all eligible genes, were assessed by withholding one parental and one RTP replicate per line and repeating gene selection using only the remaining samples. The nine splits per line produced 81 overlapping combinations. The smallest finite size was selected that was feasible in every combination, gave positive held-out RTP-minus-parental score differences in ≥95% of combinations in each line, retained ≥90% of the best feasible median difference in each line, and achieved a classification AUC ≥8/9 when genes were selected in either line alone and evaluated in the other. This procedure selected 50 genes per direction. These analyses assessed internal robustness; drug-response measurements were not used for gene or size selection.

Scores were calculated using a custom implementation of the normalized-rank formulation of singscore^65^. Expression was ranked within each sample across the fixed 19,094-gene background, using average ranks for ties. Experimental expression was normalized by union-exon length from EnsDb.Hsapiens.v86; DepMap expression was supplied as log₂(TPM + 1). For the balanced signature, the mean rank of the 50 downregulated genes was subtracted from the mean rank of the 50 upregulated genes and divided by 19,044 (19,094 − 50). Higher scores indicate greater concordance with the RTP transcriptional state.

DepMap models annotated as melanoma were included irrespective of genotype and matched by ModelID to the PRISM Repurposing Public 24Q2 extended-primary matrix^42,43^. The analysis included 6,767 single-agent profiles at 2.5 µM and 46 melanoma models, with 35-45 complete score–response pairs per profile. Pearson correlations were calculated between the continuous RTP-state score and log₂ relative viability; negative correlations indicate lower viability at higher scores. Two-sided p values were adjusted across all 6,767 profiles using the Benjamini–Hochberg method. Profiles were ranked by Pearson r. Lipid-related compounds were annotated using curated mechanism-of-action and target information.

### Reverse phase protein array

Cells were lysed with 1% Triton X-100, 50 mM HEPES, pH 7.4, 150 mM NaCl, 1.5 mM MgCl₂, 1 mM EGTA, 10% glycerol, and protease and phosphatase inhibitor cocktails (Sigma-Aldrich, #11873580001 and #04906837001). Lysates were denatured in sample buffer containing 10% glycerol, 2% SDS, 0.06 M Tris-HCl, pH 6.8, and 1/40 volume of 2-mercaptoethanol for 5 min at 95°C. RPPA was performed by the Functional Proteomics RPPA Core Facility at MD Anderson Cancer Center^65^.

Core-normalized log₂ RPPA signals were analyzed in R using limma. CD02 time-course comparisons were fitted separately within each cell line and time point against time-matched DMSO controls. Multi-condition drug-response and RTP data were analyzed using an experimental-group model incorporating a replicate term, sample-quality weights, and robust empirical-Bayes moderation with an intensity-dependent variance trend. Differential abundance was assessed using moderated t-tests, with Benjamini–Hochberg correction across all antibody readouts separately within each contrast. FDR ≤0.05 was considered significant.

Heatmaps summarize proteins and phosphoproteins prioritized by effect magnitude and relevance to the indicated biological processes. Displayed readouts met FDR ≤0.05 and FC ≥1.25 or ≤0.80 in a corresponding treatment-versus-control comparison in at least one cell line. Colors represent row z-scores of normalized log₂ signals across displayed samples within each cell line.

### Statistical analysis

Data were analyzed and plotted using GraphPad Prism, Microsoft Excel, R or Python with assistance from Astra6 (OpenAI). Data are presented as mean ± SD or median with interquartile range as indicated in each figure legend. The number of biological replicates (n) is indicated in each figure legend. Statistical differences between two experimental groups were determined using unpaired, two-tailed Student’s *t*-tests, unless otherwise specified in the figure legends. P <0.05 was considered significant after the stated multiple-comparison correction, where applicable.

Cell viability and cell death in RASi rechallenge and combination-treatment experiments were analyzed by one-way ANOVA within each cell line and, where applicable, each cell state. Rechallenge time points were compared separately within each cell line and treatment regimen. The effects of S6K2 knockdown (EV, sh4 or sh6) and RASi treatment (absent or present) on cell death were assessed by two-way ANOVA including their interaction. Tukey’s multiple comparisons test was used for all pairwise comparisons within each analysis family, including all 15 comparisons among the six knockdown and treatment conditions. Analyses were performed in GraphPad Prism (version 9.0.0), and Tukey-adjusted P values were independently checked in Python using SciPy (version 1.18.1).

In vivo data were analyzed using R (version 4.6.0), nlme (version 3.1-169), and clubSandwich (version 0.7.0), with individual mice treated as biological replicates. Longitudinal tumor volumes were natural-log transformed and analyzed using linear mixed-effects models fitted by restricted maximum likelihood, with mouse-specific random intercepts and slopes. Models included treatment, time, and treatment-by-time interactions, with model-specific covariates and time functions described in the figure legends. Comparisons assessed tumor-growth trajectories, model-estimated volumes, or post-switch tumor growth, as indicated. Inference used mouse-cluster CR2 covariance estimates and small-sample HTZ Wald tests. We assigned a volume of 4 mm³ to post-treatment tumors recorded as palpable but unmeasurable, corresponding to dimensions of 2 × 2 mm using volume = length × width²/2. These assigned values were included in plotting and log-volume analyses. Recorded pretreatment zeros were retained for plotting and interpolation; missing observations were not assigned zero or 4 mm³. Interpolated plotting values were excluded from statistical models. WM4319 tumor volume at Day 42 was compared between RASi and sequential combination treatment using ANCOVA of log-transformed volume, adjusted for measured log-transformed Day 0 volume, with CR2 covariance and Satterthwaite inference. Adjusted geometric mean volume ratios and 95% confidence intervals were reported. Longitudinal comparisons were Holm-adjusted within each model’s comparison family; the single ANCOVA comparison was reported without multiplicity adjustment. Time to the first measured tumor volume >1,000 mm³ was summarized using Kaplan–Meier curves and compared using log-rank tests, stratified by experiment where applicable. Animals without a recorded volume event, including deaths without a preceding threshold crossing, were censored at their last tumor measurement. Comparison families, analysis windows, and exclusions are specified in the figure legends. Tests were two-sided, with p<0.05 considered significant after the stated correction where applicable.

## DECLARATION OF GENERATIVE AI AND AI-ASSISTED TECHNOLOGIES

The authors utilized Astra 6 (OpenAI) as coding assistants in Python and R for data analysis and visualization of panels in selected figures (Figure 2A, Figure S2A, Figure 4A-C and H-I, Figure S4A-C and F-G, Figure 5C-E and G, Figure S5A-E Figure 7A-D and Figure S7A-F). Specific details are noted in the methods. All outputs were reviewed and edited by the authors who take full responsibility for the final content of the publication.

